# Local and systemic immune responses following challenge with human vaginal bacteria in gnotobiotic and germ-free mice

**DOI:** 10.64898/2026.12.07.772057

**Authors:** Marlyd E. Mejia, Libbie Ogilvie, Holly Branthoover, Cilicia Nascimento, Jacob J. Zulk, Samantha Ottinger, Arushana A. Maknojia, Camille Serchejian, Zainab A. Hameed, Addison B. Larson, Vicki Mercado-Evans, Korinna Ruiz, Morgan H. Sekou, Risha Parmar, Colleen K. Ardis, Bishnu Joshi, Alexandre F. Carisey, Fabiola Gutierrez Cortez, Chelsea Calderon, Stephanie W. Fowler, Kathryn A. Patras

## Abstract

In the absence of health-associated *Lactobacillus*, the human vaginal microbiota may comprise diverse communities, often accompanied by pathobiont colonization and symptoms. Yet, how endogenous vaginal microbes shape mucosal immunity at baseline and following pathobiont exposure remains poorly understood. To investigate this, we generated humanized vaginal microbiota mice by colonizing germ-free (GF) mice with pooled human vaginal communities (HVM) or primarily human vaginal *Lactobacillus* isolates (HVML). Neither model established persistent communities resembling the human vaginal microbiota. We therefore examined how transient microbial exposure influences mucosal and systemic immunity by administering health-associated *L. crispatus* or the pathobionts group B *Streptococcus* (GBS) or *Prevotella bivia* to GF mice or an established humanized microbiota (HMb) mouse line. Bacterial burdens and immune cell populations in vaginal, uterine, and splenic tissues were assessed over time. Following microbial challenge, GF mice exhibited altered vaginal neutrophil dynamics and reduced uterine Siglec-F^+^ myeloid frequencies compared with HMb mice. Despite transient colonization, vaginal microbial exposure resolved differences in splenic B cell subsets between GF and HMb mice, supporting that mucosal microbial interactions can influence systemic immunity. These findings highlight the limitations of murine models in recapitulating the human vaginal microbiota while also demonstrating their utility for investigating microbiota-driven immune responses.

## INTRODUCTION

The human vaginal microbiota, often dominated by a single *Lactobacillus* species such as *L. crispatus*, is strongly associated with women’s health outcomes including fertility, birth outcomes, and susceptibility to infection[1–3]. In the absence of *Lactobacillus* dominance, the vaginal microbiota instead comprises a diverse community of obligate and/or facultative anaerobes often characterized by elevated vaginal pH, temporal community instability, and increased risk of adverse health outcomes[4]. A subset of women harboring these more heterogenous communities are diagnosed with vaginal dysbioses including bacterial vaginosis (BV) and aerobic vaginistis. BV is a common, but poorly understood, condition often accompanied with clinical symptoms including discharge, odor, and “clue” cells[5,6]. While no single organism is definitively associated with BV, several taxa have been implicated, such as *Prevotella bivia,* which increases in relative abundance prior to BV onset[7]. Conversely, AV is an inflammatory condition presenting with vaginal erythema, pain, purulent discharge, and increased abundance of facultative anaerobes including group B *Streptococcus* (GBS)[8,9]. Although antibiotic treatment can alleviate BV and AV symptoms, recurrence is common, and the contributions of specific microbes are not fully established[5,9].

The vaginal microbiota is also closely associated with mucosal immune status. Compared with healthy controls, women with BV exhibit subclinical inflammation, including elevated vaginal IL-1β[10,11], whereas women with AV display multiple increased inflammatory cytokines and extensive recruitment of activated leukocytes[9]. *In vitro* vaginal epithelial models further demonstrate the immunomodulatory capacity of live bacteria or their metabolites. *Lactobacillus* spp. generally dampen inflammatory responses whereas risk-associated bacteria can activate pathogen recognition receptors and stimulate production of inflammatory cytokine and antimicrobial proteins[12–14]. Still, important questions remain regarding the causative nature of BV- and AV-associated bacteria to disease onset and the influence of mucosal immunity and endogenous microbes on symptom development and disease recurrence.

Murine models provide valuable insight into host-microbe interactions at the vaginal mucosa, demonstrating epithelial exfoliation driven by *P. bivia* and *Gardnerella vaginalis*[15], robust chemokine production following GBS introduction[16], and anti-inflammatory effects of vaginally administered *Lactobacillus* spp. during bacterial and fungal infections[17,18]. However, translation of findings to humans is hindered by multiple physiological differences between the two species. These include the near-neutral pH of the mouse versus the more acidic human vagina[19], rapid estrous cycle-dependent histological changes in the murine vaginal epithelium compared with the more stable human epithelium[20], and the distinct murine vaginal microbiota, which although often dominated by a single taxa, lacks the *Lactobacillus* predominance characteristic of humans[21,22]. Several strategies have been explored to address this latter distinction with limited success. Conventional laboratory mice rapidly clear human vaginal *L. crispatus*, typically within one week[21]. Administration of steroid hormones or glycogen[23], or prolonged delivery via electrospun fibers[24], have not substantially extended colonization. Other groups have inoculated germ-free mice with human vaginal communities by applying human vaginal swabs directly to the mouse[25] or inoculating neonatal mice via oral gavage on the day of delivery[26], although neither approach resulted in sustained colonization by human vaginal microbes.

Here, we adapted a strategy previously developed to generate humanized microbiota (HMb) mice stably colonized with human gut microbes[27], in which adult germ-free (GF) mice are inoculated with high-density, pooled human microbial communities. While this strategy failed to yield stable colonization of human vaginal communities or *Lactobacillus* consortia, we leveraged GF mice to investigate how transient exposure of health and risk-associated vaginal bacteria influences mucosal and systemic immunity, using HMb mice[27] as a comparator. These studies confirm the inability of human vaginal *Lactobacillus* to establish long-term murine colonization while providing insight into how health- and risk-associated vaginal bacteria shape mucosal and systemic immunity.

## MATERIALS & METHODS

### Animals

Studies were performed under Baylor College of Medicine (BCM) Institutional Animal Care and Use Committees (IACUC) approval (protocol AN-8233). Specific-pathogen-free (sourced from Jackson Labs, 000664) C57BL/6J male and female mice were acquired from the BCM Center for Comparative Medicine production colony. Germ-free C57BL/6J male and female mice were bred and maintained in sterile isolators by the BCM Gnotobiotic Core. Humanized Microbiota mice (HMb mice) mice were bred and maintained in sterile housing as described[27]. Mice were aged 6-15 weeks unless otherwise indicated. Mice ate and drank *ad libitum* under a 12h/day light cycle with housing conditions maintained at 68-72°F and 30-70% humidity.

### Establishing gnotobiotic mouse models

Human vaginal swabs were self-collected by ten healthy women with a mean age of 31.1 years [24-52 years] under written informed consent and approval from the BCM Institutional Review Board (protocol H-47537). Swabs were resuspended in 2mL phosphate buffered saline (PBS), plated on de Man, Rogosa, and Sharpe (MRS) agar for isolate cultivation, stored at -20°C for DNA extraction, or stored in 25% glycerol at -80°C. To prepare the Humanized Vaginal Microbiota (HVM) inoculum, glycerol stocks from each donor were thawed, pooled, and pelleted at 3200×*g* for 10 minutes. GF C57BL/6J males and females (*n*=10/sex) were orally gavaged with 100µL, and females vaginally treated with 10µL, of inoculum containing 3.8×10^4^ CFU/µL. The inoculum dose was determined by plating on MRS agar. F0 HVM mice were maintained in a single gnotobiotic isolator for 2 weeks prior to mating and 6 months prior to exit and continued breeding. Mice were housed in sterile housing as done for HMb mice.

The *Lactobacillus* specific Humanized Vaginal Microbiota model (HVML) was founded using a cocktail of six clinical isolates (*L. crispatus* VSI04, *L. gasseri* VSI06 and VSI26, *L. fermentum* VSI05 and VSP_009Lf, and *E. faecalis* VSP_009Ef) obtained from human swabs referenced above. VSI strains are whole genome sequenced[28]. Secondary inoculation included *L. crispatus* VSI04 and *L. gasseri* VSI26 with the addition of reference strains *L. crispatus* ATCC 33820 and *L. gasseri* ATCC 33323. Isolates were grown overnight in MRS, subcultured 1:10 in 2 mL MRS, centrifuged at 3200×*g* for 5 minutes, resuspended in 0.5 or 1.5mL PBS and pooled. GF C57BL/6J male and female mice (*n*=10/sex) were inoculated with 100µL orally, and females with 10µL vaginally, at 8.5×10^5^ CFU/µL. F0 HVML mice were maintained in a single gnotobiotic isolator for 2 weeks prior to mating and then exited at 6 months. F1 mice were bred and housed in sterile housing as done for HMb mice.

### 16S rRNA amplicon sequencing

DNA was extracted using the Quick-DNA Fungal/Bacterial Microprep Kit (Zymo Research) following manufacturer’s instructions, with homogenization extended to 15 minutes during lysis and DNA elution in 20µL of molecular grade water. Amplification and sequencing of the 16S rRNA V4 region were performed by BCM Center for Metagenomics and Microbiome Research or SeqCoast (microbially challenged HMb mice) using the Illumina 16Sv4 and Illumina MiSeq v2 2×250bp protocols as described[21]. Sequences were joined, trimmed to 150bp reads, and denoised using Deblur through QIIME2 v2022.8. Operational Taxonomic Units (OTUs) were assigned using Greengenes2 reference tree. QIIME2 was used to output OTUs, Shannon, and weighted normalized unifrac and Bray-Curtis distances. PCoA plots were created in R version 4.4.2(2024-10-31)--“Pile of Leaves”.

Reads were cleaned using Decontam. Taxa present in more than two samples, excluding blanks, were retained. HVML samples, with a known 6 taxa maximum, were also used to flag contaminants. *Sphingomonadales*, all *Thermus* genera, and the orders *Deinococcales*, *Rhizobales*, *Thermothrix*, and *Aquificales* were manually removed. All taxa appearing at <100 total reads were removed (275 taxa), except when more than 10% came from a single human vaginal swab/inoculum.

### Bacterial strains used for microbial challenge

GBS A909 (ATCC BAA-1138) was grown overnight in Todd-Hewitt Broth (THB) at 37°C. *Prevotella bivia* ATCC29303 Strep^R^ was grown anaerobically in a Coy anaerobic chamber at 37°C in Tryptic Soy Broth (TSB) with 5% laked, defibrinated sheep blood for three days[21]. A spontaneous streptomycin-resistant (Strep^R^) derivative of *L. crispatus* VSI04[28] was generated by plating on MRS containing 1000μg/mL Streptomycin. The newly derived *L. crispatus* VSI04 Strep^R^ isolate was grown over two nights in MRS containing 1000μg/mL Streptomycin. Cultures were washed twice in PBS and preserved in 5% glycerol. GF and HMb mice were vaginally inoculated as described[21] with 10µL of PBS or bacterial stock diluted in PBS 10-fold to achieve 1.3×10^7^ CFU (*L. crispatus*) and 3.5×10^6^ CFU (*P. bivia*), or 100-fold for 4.5×10^6^ CFU (GBS). Vaginal PBS lavages, performed as described[29], were collected prior to each inoculation and for the following 7 days. GF mice were only lavaged on the day prior, and one or seven days after, each inoculation. Only HMb mice in pilot experiments were synchronized with 0.5mg β-estradiol prior to inoculation, as previously described[27].

### Preparation of tissue samples for flow cytometry

Reproductive tract tissues, blood, spleens, and colonic lamina propria were processed as previously described[30,31]. Briefly, samples were passed through a 1000μL filtered pipette tip, mixed with collagenase (0.2mg/mL) and DNase (50μ/mL), and incubated at 37°C shaking at 250rpm. At 30 minutes, single cell suspensions were passed through a 30μm filter into 800μL of RPMI with 10% FBS. Larger pieces of tissue were incubated for another 30 minutes and the process was repeated. Antibodies were combined at concentrations provided in **Table S1**. Data were acquired using a 3-laser BD LSRFortessa (HVM study) or 5-laser BD FACSymphony (all other studies) and post-acquisition analyses performed using FlowJo software v10.10.0.

### Steroid hormone ELISAs

Blood collected via heart puncture was coagulated at room temperature for 30 minutes, centrifuged for 10 minutes at 10,000×*g*, and serum was stored in -20°C. Progesterone (Crystal Chem #80559) and estrogen (Biomatik #EKF60783) were measured via ELISA according to manufacturer’s directions and estrogen to progesterone ratios (E:P) were calculated.

### Statistics

Generation of HVM and HVML lines were performed as distinct experiments with sample sizes indicated in figure legends. Baseline characterization and bacterial challenge experiments were performed on a minimum *n*=4 in at least two independent experiments with data combined prior to statistical analyses. Data are represented as medians with interquartile ranges (box and whisker plots showing all points) or medians as circles with IQ ranges as lines. Data were analyzed by two-way ANOVA with Šídák’s multiple comparisons test or Mann-Whitney U test as indicated in figure legends. FlowJo T-REX plugin was used to determine >95% contributions of HMb or GF status on immune cell populations. Dimensionality reduction plots were created by R using PCoA plots of Bray-Curtis distances and PERMANOVA, or FlowJo plugins UMAP and Phenograph. Analyses and visualization were performed with GraphPad Prism v11.1.0 (GraphPad Software Inc.). *P* values of <0.05 were considered statistically significant.

## RESULTS

### Predominant human vaginal microbes do not stably colonize germ-free mice

Vaginal swabs from 10 women were pooled, producing an inoculum that was 46% *Lactobacillus* with health- and dysbiosis-associated taxa at lower abundances (**Fig. 1A-B, Fig. S1A**). Seven-week-old germ-free (GF) male and female mice were orally gavaged with 10^6^ CFU, and females were vaginally inoculated. 16S rRNA V4 sequencing of the inoculum before and immediately after derivation of the mouse line showed maintained taxa proportions (**Fig. 1B, Fig. S1A**). The resulting <u>h</u>umanized <u>v</u>aginal <u>m</u>icrobiota (HVM) mice were acclimated for two weeks prior to collecting vaginal swabs and setting up breeding pairs. At two weeks post-inoculation, seven mice displayed a single dominant (≥50%) vaginal taxa (*Escherichia*, *Enterococcus*, *Bacteroides*, or *Streptococcus*) and three mice had a heterogenous community (**Fig. 1C**). By week seven, all vaginal compositions were predominantly *Enterobacter*, with *Escherichia* and *Enterococcus* re-emerging at week eleven (**Fig. 1C**). Sustained fecal detection of *Enterobacter*, *Escherichia*, and *Enterococcus* supports the possibility of a gut reservoir for bacterial re-introduction to the vagina (**Fig. 1C, Fig. S1B**). Viability of vaginal taxa was confirmed by sequencing cultivated colonies from aerobic and anaerobic conditions (**Fig. S1C**). HVM mice retained 27 taxa from the inoculum, 11 of which were shared between vaginal and fecal samples. Over half of the inoculum taxa were not detected in any mouse sample, and an additional 44 taxa were detected in murine samples but not the inoculum (**Fig. 1D**). Samples became more distinct from the inoculum and between body sites over the eleven-week period (**Fig. 1E**). *Lactobacillus* was detected in vaginal, but not fecal, samples (**Fig. 1F**).

**Figure 1.**
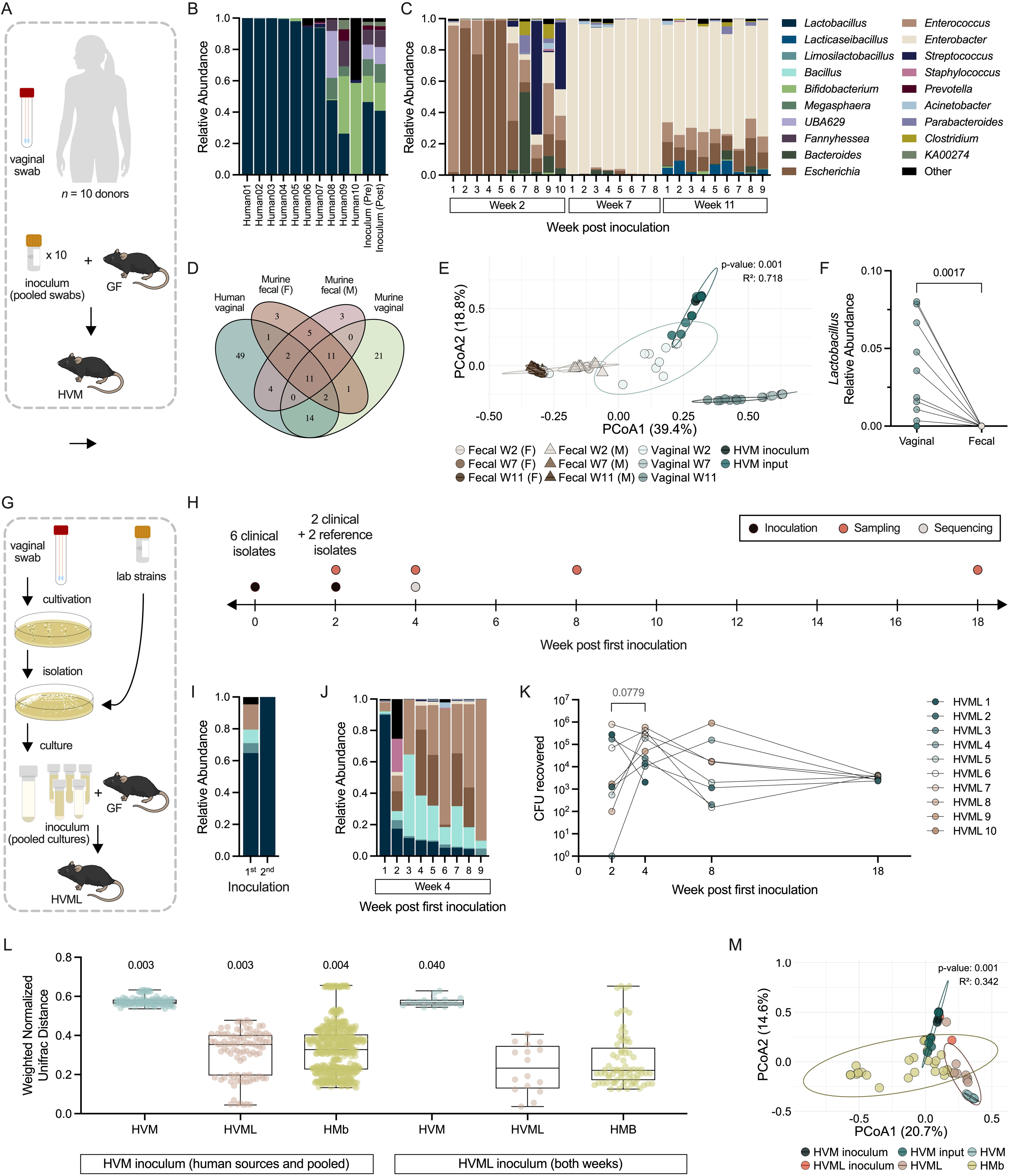
Vaginal microbial compositions following inoculation of GF mice with human vaginal microbes. **A**) Derivation of the humanized vaginal microbiota (HVM) colony via oral and vaginal inoculation of 7-week-old germ-free (GF) mice with a consortium of 10 pooled vaginal communities. **B**) Microbial compositions of the ten donor vaginal communities and pooled inoculum pre-entry into and post-exit from the isolator. **C**) Vaginal compositions of HVM mice at weeks 2, 7, and 11 post inoculation. **D**) OTUs shared between the human-sourced inoculum (individual input and pre/post inoculum) and HVM murine vaginal and fecal samples from all timepoints, F: female; M: male. **E**) PCoA of Bray-Curtis distances of fecal and vaginal microbial drift over time. The HVM inoculum point represents the pooled inoculum given to mice, and the HVM input points reflect the individual donor samples used to create the HVM inoculum. **F**) Paired relative abundances of fecal and vaginal *Lactobacillus*. **G**) Cultivation and pooling of clinical and lab strains of *Lactobacillus* used in the oral and vaginal inoculation of 11-week-old GF mice for derivation of the humanized vaginal microbiota-*Lactobacillus* (HVML) colony. Isolates were grown individually and pooled to form the HVML inoculum. **H**) Timeline of inoculation and vaginal swabbing for bacterial burden quantification and sequencing. **I**) Microbial composition of each HVML inoculum. **J**) Vaginal compositions of HVML mice two weeks after the second inoculation (week 4 post first inoculation). **K**) Vaginal bacterial burdens tracked per mouse over weeks 2, 4, 8, and 18 measured as CFU. **L**) Weighted normalized unifrac distances between mouse models (HVM, HVML, HMb mice) and inoculum. **M**) PCoA of weighted normalized unifrac distances assessing dissimilarity between mouse models (HVM, HVML, HMb mice) and inoculum. Each bar (B-C, I-J) or symbol (E-F, K, M) represents a single mouse or (L) pairwise distance comparison between samples of different groups. All microbial data were generated from 16S rRNA gene amplicon sequencing. All compositional data are reflective of the microbial legend at the top right corner. Data were analyzed via PERMANOVA on Bray-Curtis (E, M) and weighted normalized unifrac (L), Wilcoxon matched-pairs signed rank test (F), Friedman test with Dunn’s multiple comparisons (K). Significant *P*-values are shown in black, *P*-values <0.1 are shown in grey. CFU: Colony forming units.

### A simplified consortium of primarily *Lactobacillus* was insufficient to achieve persistent vaginal colonization

Eleven-week-old GF male and female mice were vaginally and orally seeded with a consortium of human vaginal isolates, resulting in <u>h</u>uman <u>v</u>aginal <u>m</u>icrobiota-*<u>L</u>actobacillus* (HVML) mice (**Fig. 1G,H**). The first inoculation contained five *Lactobacillus* strains (3 species) and an *E. faecalis* strain included to promote gastrointestinal colonization (**Fig. 1H-I, Fig. S1D**). Two weeks later, a second inoculation containing four *Lactobacillus* strains (2 species) was administered (**Fig. 1H-I, Fig. S1D**). Two weeks after the second inoculation, only one mouse achieved predominance of *Lactobacillus*, although low levels of *Lactobacillus* and *Enterococcus* were detected in all mice at this timepoint (**Fig. 1J**). One of the *Lactobacillus* isolates was contaminated by a *Bacillus* sp. which was detected in sequencing of the first inoculum and all week 4 vaginal samples (**Fig. 1I-J**). *Escherichia*, likely an isolator contaminant, not present in the inoculum, was detected in 8/9 mice (**Fig. 1J**). Live bacteria were detected in vaginal swabs through 18 weeks, stabilizing at ∼10^4^ CFU, lower than the ∼10^6^ CFU observed in humanized microbiota (HMb) mice[21](**Fig. 1K**).

### The murine vaginal microbiome is distinct between lines and shifts across time and generations

Vaginal microbial compositions of HVM and HVML mice, along with previously described HMb mice[21], were compared to HVM and HVML inocula using weighted normalized UniFrac distances to account for abundance, prevalence, and phylogenetic dissimilarity. While all mouse lines were distinct from the HVM inoculum and the human donor sources they were derived from, only HVM mice were significantly dissimilar from the *Lactobacillus*-dominant HVML inoculum (**Fig. 1L**). Variations in dispersion contributed to the clustering of HVM mice away from their inoculum (pseudo-F=5.69, *p*=0.005) and other mouse lines (pseudo-F_HVML_=29.68, *p*_HVML_=0.005; pseudo-F_HMb_=9.36, *p*_HMb_=0.0467)(**Fig. 1M**). Further characterization of vaginal microbial composition in HVM and HVML lines was performed in young (∼2-3 months) and aged (∼12 months) mice from founders (F0) and F1-2 offspring. Vaginal microbiota profiles in aged mice were marked by abundance of *Staphylococcus* (**Fig. S1E**). While no differences in alpha diversity were observed in young versus aged F0 HVM or HVML mice, unpaired F1-2 HVML mice displayed decreased Shannon diversity with age, a phenomenon not observed between age-matched young and aged HMb mice from generations F19-21 (**Fig. S1F**). HVM F0 and F1 mice significantly differed in composition while HVML generations clustered similarly (**Fig. S1G-H**). Likewise, comparisons of HMb mice from earlier (F12-15) and later (F19-21) generations revealed greater dissimilarity and dispersion within the colony over time (**Fig. S1I-J**).

### Myeloid and T cell subsets distinguish reproductive immune profiles between conventional, HVM, and germ-free mice

Flow cytometry was performed on the vagina, cervix, uterus, and gut lamina propria of conventional, HVM F1, and GF mice, all on the C57BL/6J background (gating scheme provided in **Fig. S2A**). Although HVM and conventional mice had distinct vaginal communities (**Fig. 2A**), proportions of total immune cells (CD45^+^) were similar (**Fig. 2B**). Compared with conventional mice, HVM mice displayed increased proportions of vaginal and cervical low side scatter (SSC^low^) myeloids and lower proportions of neutrophils, with the latter finding also seen in the cervix of GF mice (**Fig. 2C-D**). No differences in myeloid populations were observed in the uterus (**Fig. 2E**) nor in broad lymphocyte populations within reproductive tissues (**Fig. S2B-D**). Sex-specific differences were observed in the lamina propria, including decreased lymphocyte (CD11b^-^, CD11c^-^) proportions in male HVM mice compared with HVM female and conventional male counterparts (**Fig. S2E**). Proportions of CD8^+^ T cell and other non-B cell proportions were also decreased in HVM males compared with HVM females (**Fig. S2E**). Within naïve (CD62L) or tissue-resident memory (CD69) T cell subsets, HVM mice displayed higher proportions of naïve CD8^+^ T cells in the vagina and cervix compared with GF mice, and higher proportions in the cervix and uterus compared with conventional mice (**Fig. 2F-H**). CD8^+^ memory T cell precursor (CD62L^+^, CD69^+^) proportions were consistently lower in HVM mice compared with conventional mice across reproductive tissues (**Fig. 2F-H**). GF mice displayed higher proportions of double-negative vaginal CD8^+^ T cells compared with both colonized lines, and higher CD8^-^ T cells in the uterus compared with conventional mice (**Fig. 2F-H**). In the cervix, GF mice displayed higher proportions of a dendritic cell subset (CD11b^+^, CD24^+^) compared with conventional mice, a difference not observed in any other tissue (**Fig. 2F-H**, **Fig. S2F**). These data support that the reproductive immune landscape differs across mice with distinct and/or absent vaginal microbes.

**Figure 2.**
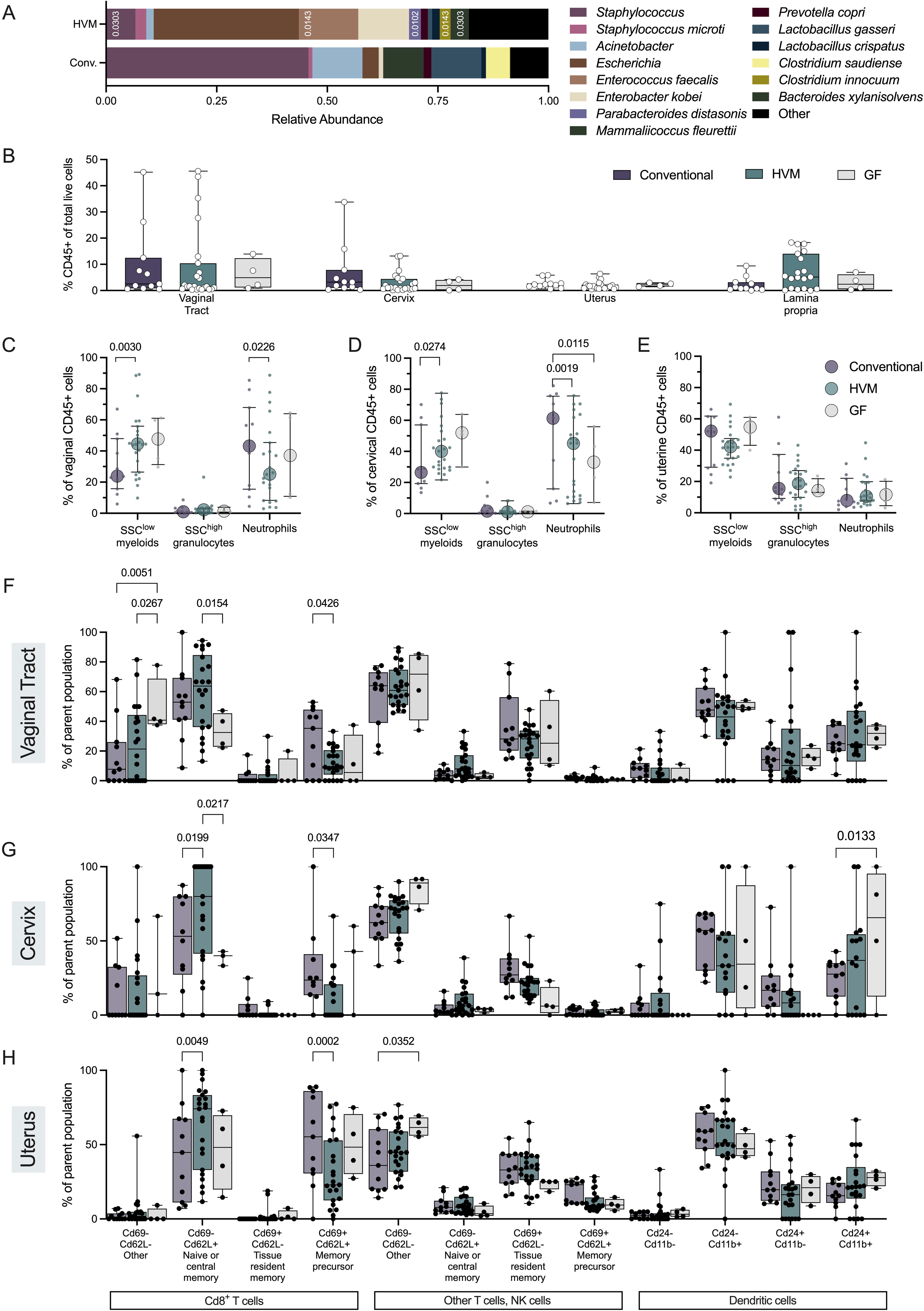
Variation in mucosal immune populations in microbially colonized and germ-free mice. Reproductive tract immune populations of microbially colonized (conventional and HVM) and microbially deficient (GF) mice were assessed by flow cytometry. **A**) The average relative abundance of vaginal taxa in HVM and conventional mice as determined by 16S rRNA gene amplicon sequencing. **B**) Proportions of CD45^+^ immune cells out of total live cells in vaginal, cervical, uterine, and colonic lamina propria tissues in conventional, HVM, and GF mice. Proportions of myeloid cell populations out of total CD45^+^ immune cells in the **C**) vaginal tract, **D**) cervix, and **E**) uterus. Breakdown of CD8^+^ T cells, other CD8^-^ lymphoid cells, and dendritic cell subsets as a percent of the parent population (listed on the x-axis) in **F**) vaginal, **G**) cervical, and **H**) uterine tissues. Data are represented by mean relative abundances of microbes in conventional (*n*=11) and HVM (*n*=19) mice (A), and box-and-whisker plots showing individual conventional (*n*=11), HVM (*n*= 23), and GF (*n*= 4) mice(B, F-H). Large symbols represent medians and smaller symbols represent individual mice (C-E). Interquartile ranges are shown. Data were analyzed by (B-H) two-way ANOVA with Tukey’s multiple comparisons test. Significant *P*-values are shown.

### Colonization patterns of human vaginal bacteria minimally differ in HMb and GF mice

We next used microbially-colonized and GF mice to determine how endogenous vaginal microbes influence bacterial persistence and immune responses to human vaginal bacteria reflective of health and disease-associated states. We selected HMb mice which can display vaginal *Lactobacillus* dominance[21] unlike HVM and HVML lines. Pilot studies in estradiol-synchronized HMb mice revealed that vaginal inoculation of pathobionts 16 days apart enhanced proportions of splenic CD8^+^ T cells after secondary exposure (**Fig. S3A-E**), so this time course was selected to assess local and systemic immune responses to human vaginal microbes in HMb and GF mice (**Fig. 3A**). Tissues were harvested one day following inoculation (day 1 and 17) and seven days after re-exposure (day 23). HMb mice were vaginally lavaged prior to inoculation and for the duration of a week whereas lavages of GF mice were restricted to reduce risk of isolator contamination (**Fig. 3A**).

**Figure 3.**
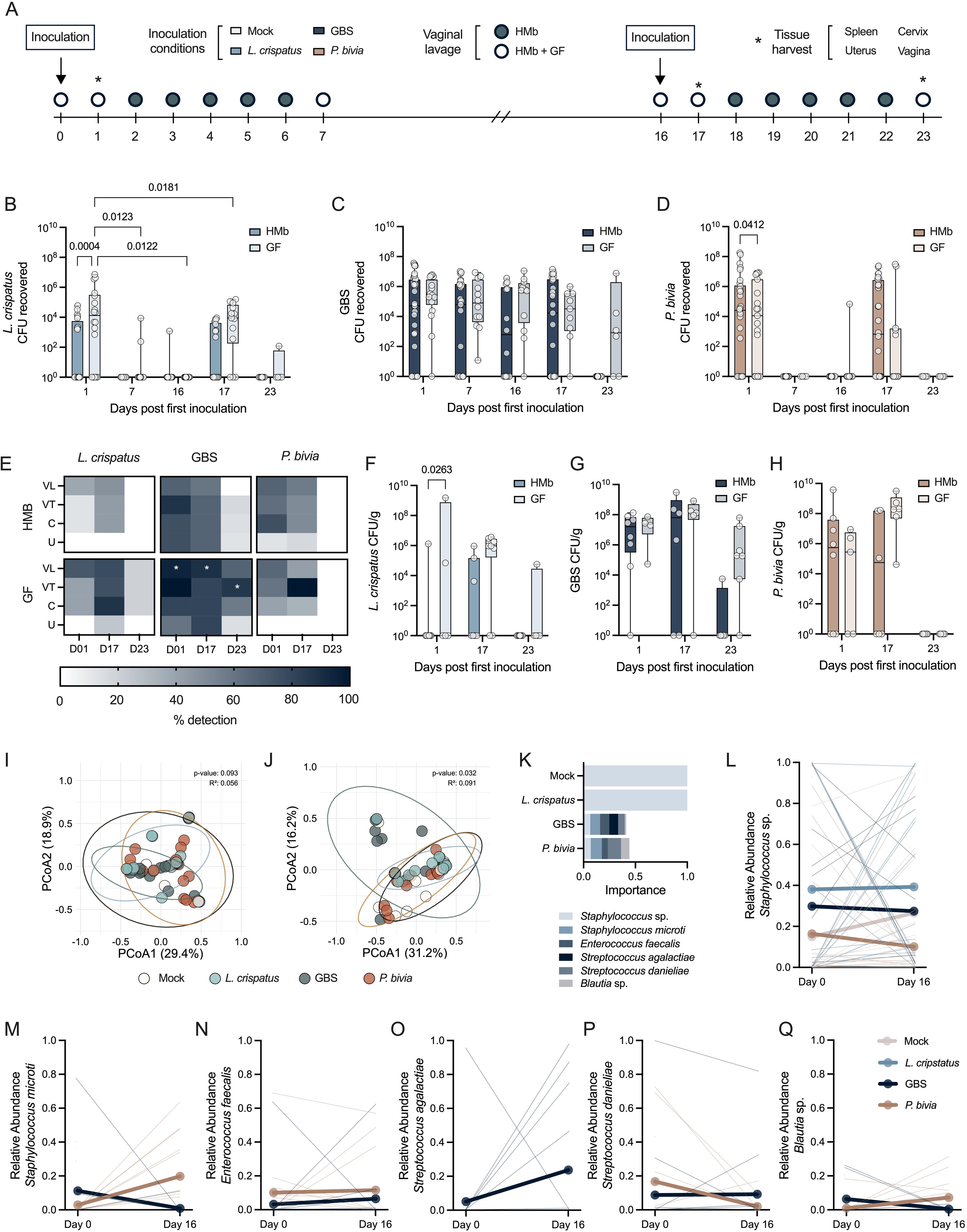
Reproductive tract microbial composition and bacterial burdens after vaginal bacterial exposure in the presence and absence of endogenous microbiota. **A)** Experimental design for bacterial challenge and tissue harvest in HMb and GF mice. Vaginal lavage recovery of **B**) *L. crispatus*, **C**) GBS, or **D**) *P. bivia* after inoculation. **E**) Detection rates of *L. crispatus*, GBS, or *P. bivia* in reproductive tissues over time, and compared between HMb and GF mice. Vaginal tissue recovery of **F**) *L. crispatus*, **G**) GBS, or **H**) *P. bivia* after inoculation. PCoA of HMb mice vaginal microbial community clustering by Bray-Curtis distances prior to the **I**) first and **J**) second inoculation. **K**) Top five species associated with each treatment group and their paired relative abundances: **L**) *Staphylococcus* sp., **M**) *S. microti*, **N**) *E. faecalis*, **O**) *S. agalactiae*, **P**) *S. danieliae*, and **Q**) *Blautia* sp. prior to each inoculation, on days 0 and 16, in HMb mice. Data are represented by box-and-whisker plots showing all points (*n*=4-37 for lavages including optimization experiments shown in Fig. S3, and *n*=4-10 for tissues in final flow run) (B-D, F-H), PCoA plots depicting points as individual mice (I-J), importance values of taxonomic features (K), and bold lines showing mean relative abundances of taxa on inoculations days superimposed on lines indicating taxonomic abundance per individual mouse in a given treatment condition (L-Q). Data were analyzed by two-way ANOVA with Tukey’s multiple comparisons test (B-D, F-H), Fisher’s exact test comparing HMb and GF mice across matching conditions (E), PERMANOVA(I-J), and Random Forest Regression on 50 estimators (K). \**P*<0.05, all other significant *P*-values are shown. VT= vaginal tract, C= cervix, U=Uterus.

Consistent with previous studies[21,23], *L. crispatus* was rapidly cleared from both HMb and GF mice, although GF displayed higher CFU one day post-inoculation (**Fig. 3B**). Conversely, GBS established persistent vaginal levels in both lines (**Fig. 3C**). *P. bivia* was only consistently detected in vaginal lavage on the day after inoculation, with higher CFU detected in HMb mice after the initial exposure (**Fig. 3D**). Rates of colonization were generally comparable across treatments, but HMb mice demonstrated significantly lower GBS detection in vaginal lavage at day 1 and 17 and vaginal tissue at day 23 (**Fig. 3E**). At the time of tissue collection, no CFU differences were detected between groups across tissues except for increased *L. crispatus* vaginal CFU at day 1 in GF mice compared with HMb mice (**Fig. 3F-H**).

HMb mice vaginal lavages collected prior to initial (day 0) and second (day 16) inoculation were subjected to 16S rRNA amplicon sequencing. Vaginal microbiome composition at day 0 was similar across groups (**Fig. 3I**); however, at day 16, vaginal microbiome composition of the GBS group separated from the other groups (**Fig. 3J**). Random forest classification of relative abundance volatility identified several taxonomic features that fluctuated between timepoints and groups (**Fig. 3K**). The net average change in relative abundance of a *Staphylococcus* sp. increased with mock (11.5%) and *L. crispatus* (1.2%) exposure but decreased with GBS (-2.3%) and *P. bivia* (-6.3%) (**Fig. 3L**). *Staphylococcus microti* decreased after GBS exposure (-10.4%) but increased in *P. bivia*-treated mice (10.6%) (**Fig. 3M**). *Enterococcus faecalis* increased with GBS (3.3%) and *P. bivia* (1.5%) exposure (**Fig. 3N**) corroborating the documented relationship between GBS and *Enterococcus*[22,30]. Not surprisingly, the greatest shift in the GBS group was the pathogen itself (i.e., *Streptococcus agalactiae*), which increased by a net of 18.5% (**Fig. 3O**). The top identifier of *P. bivia* exposure was decreased *Streptococcus danieliae* (-14.7%, **Fig. 3P**) followed by a 6.2% increase in *Blautia* sp. (**Fig. 3Q**).

### Reproductive and splenic immune cell subsets have altered baseline proportions between HMb and GF mice

To determine how the presence of endogenous microbes influences reproductive and systemic immune profiles, flow cytometry was performed on vaginal, uterine, and splenic tissues at baseline. Down-sampled representations of CD45^+^ cells from all conditions were plotted by UMAP dimension reduction and clustered by Phenograph according to marker expression (**Fig. S4A-B**). Immune populations were then binned into 13 primary clusters (**Fig. 4A**). While tissue specificity was evident, most clusters were represented across treatments and timepoints (**Fig. S4C-D**). HMb and GF mice displayed unique immune profiles largely driven by differences in marker expression with either HMb or GF groups contributing >95% of cells within specific clusters (**Fig. 4B-D, Table S2**).

**Figure 4.**
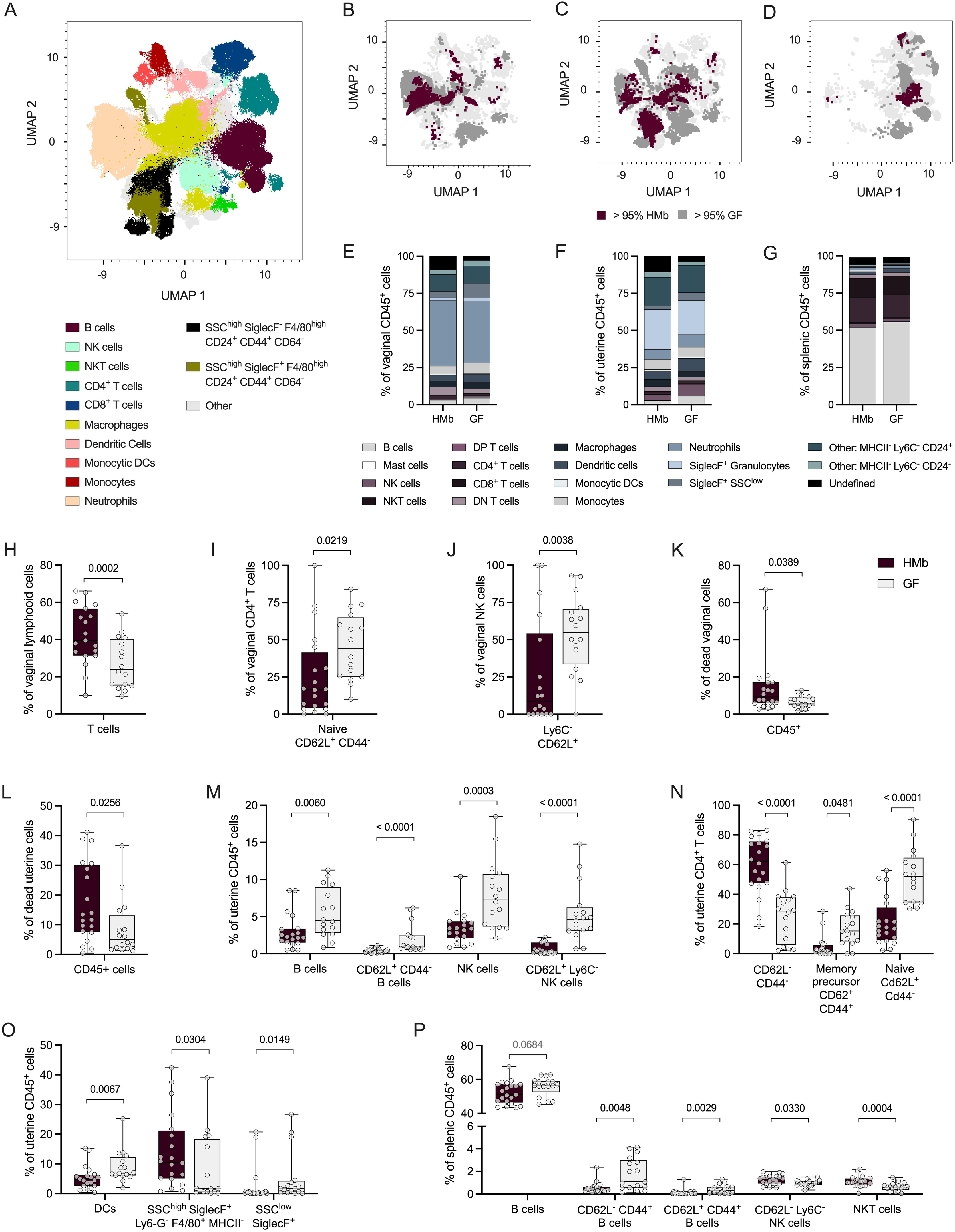
Baseline immunological and microbial compositions of HMb and GF tissues prior to bacterial challenge. A 19-color panel used to determine the immune profiles of mock-treated mice throughout a repeat-exposure model. **A**) UMAP clustering depicting cell types and nomenclature across all treatment groups, tissues, and timepoints collected over the course of the experiment. Enriched immune cell populations in HMb (dark red) or GF mice (dark grey) in the **B**) vaginal tract, **C**) uterus, and **D**) spleen. Average percent proportion of immune cell populations out of live CD45^+^ cells in the **E**) vaginal tract, **F**) uterus, and **G**) spleen. Vaginal proportions of the **H**) T cells in the live lymphoid compartment, **I**) naïve CD62L^+^ CD44^-^ cells of live CD4^+^ T cells, **J**) Ly6C^-^ CD62L^+^ subset of live NK cells, and **K**) dead cells. Uterine proportions of **L**) dead cells, **M**) B and NK populations and subpopulations as a subset of live CD45^+^ cells, **N**) subpopulations of live CD4^+^ T cells, and **O**) myeloid cell populations as subsets of live CD45^+^ cells. **P**) Splenic proportions of lymphoid cells and their subpopulations as subsets of live CD45^+^ cells. Mock-treated mice from three timepoints depicted in Figure 3A were pooled by tissue. Data represent live cells unless otherwise stated. Plots were generated by UMAP dimensional reduction and Phenograph clustering methods (A-D) showing clusters attributed through T-REX to HMb or GF mice in B-D. Data are represented by mean frequency (E-G) or box-and-whisker plots of E-G showing all points (H-P) of HMb (*n*=19-21) and GF (*n*=16-17) mice. Data were analyzed by (H-L, N) two-way ANOVA of subpopulations within a parent cell type and (M, O, P) Mann-Whitney U-test with no multiple corrections displayed on separate or consolidated plots. Significant P-values are shown in black, *P*-values <0.1 are shown in grey. DN = double negative or DP = double positive for CD4 and CD8 T cells.

Traditional gating (**Fig. S5**) was also applied on reproductive and splenic samples to calculate prevalent immune populations (**Fig. 4E-G, Table S3**). Although not different as a proportion of total CD45^+^ cells (**Fig. 4E**), T cells were a greater proportion of vaginal lymphoids in HMb compared with GF mice (**Fig. 4H**). Conversely, naïve (CD62L^+^) populations comprised a greater proportion of vaginal CD4^+^ T cells and NK cells in GF mice (**Fig. 4I-J**). Proportions of dead cells were higher in HMb mice compared with GF mice, both in vaginal and uterine tissues (**Fig. 4K-L**). Multiple innate and adaptive immune cell subsets distinguished uterine profiles between HMb and GF groups. B cells and NK cells, including naïve or immature (CD62L^+^) subsets, were more frequent in GF versus HMb mice (**Fig. 4M**). Within CD4^+^ T cells, CD62L^+^ population proportions were again increased in GF mice, with concomitant decreased proportions of CD62L^-^ cells, compared with HMb mice (**Fig. 4N**). Within uterine myeloids, GF mice displayed higher frequencies of DC and Siglec-F^+^ SSC^low^ populations, and lower frequences of prevalent Siglec-F^+^ granulocytes, compared with HMb mice (**Fig. 4O**). Within the spleen, although total proportions of B cells were not statistically distinct, GF mice displayed higher proportions of CD44^+^ subsets compared with HMb mice, whereas HMb mice exhibited increased proportions of NK and NKT subsets (**Fig. 4P**). Other immune cell populations are provided in **Table S4**. These findings point to tissue-specific immune population differences in the absence of microbial colonization.

### Challenge with human vaginal bacteria increases vaginal neutrophil and CD24^+^ myeloid frequencies in GF compared with HMb mice

Vaginal immune populations following challenge with human vaginal bacteria were visualized across timepoints and treatment groups by UMAP (**Fig. 5A**). Neutrophils and CD24^+^ myeloids were the most prevalent populations, contributing to the distinction between HMb and GF mice across treatment groups (**Fig. 5B**). Although total CD45^+^ cells/g did not fluctuate over time or with treatment (**Fig. 5C**), GF mice showed higher neutrophil frequencies than HMb mice at day 1 after initial exposure to pathogens GBS and *P. bivia*, but not *L. crispatus* (**Fig. 5D**). In contrast, GF mice displayed lower proportions of neutrophils than HMb mice one day following second challenge with *L. crispatus* or *P. bivia,* a difference retained until day 23 in *P. bivia*-treated mice (**Fig. 5D**). Nevertheless, total neutrophil counts normalized to tissue weight were not significantly different across lines and treatments (**Fig. 5E**), suggesting that differences were based on relative proportions rather than differences in neutrophil recruitment. Even so, median fluorescence intensity (FI) of neutrophil activation marker Ly6G was higher in GF mice compared with HMb mice at day 1 in the *P. bivia* treatment group (**Fig. 5F**). In CD24^+^ myeloids (MHC-II^-^, LyC6^-^, CD24^+^), differences were observed at day 17, with higher frequencies, but not normalized counts, in GF mice exposed to *L. crispatus* or *P. bivia* compared with HMb mice (**Fig. 5G**). Conversely, CD24^+^ myeloid frequencies were not different at day 23, but HMb mice exposed twice to GBS displayed higher normalized counts than their mock counterparts (**Fig. 5H**). Lastly, GF mice exposed twice to *L. crispatus*, but not GBS or *P. bivia*, had a lower macrophage MHC-II MFI at day 17 compared to Hmb mice (**Fig. 5I**). Although our primary comparison of population frequencies was between HMb and GF mice, additional significant differences were detected within GF or HMb groups when analyzed by treatment status (**Fig. S6A**).

**Figure 5.**
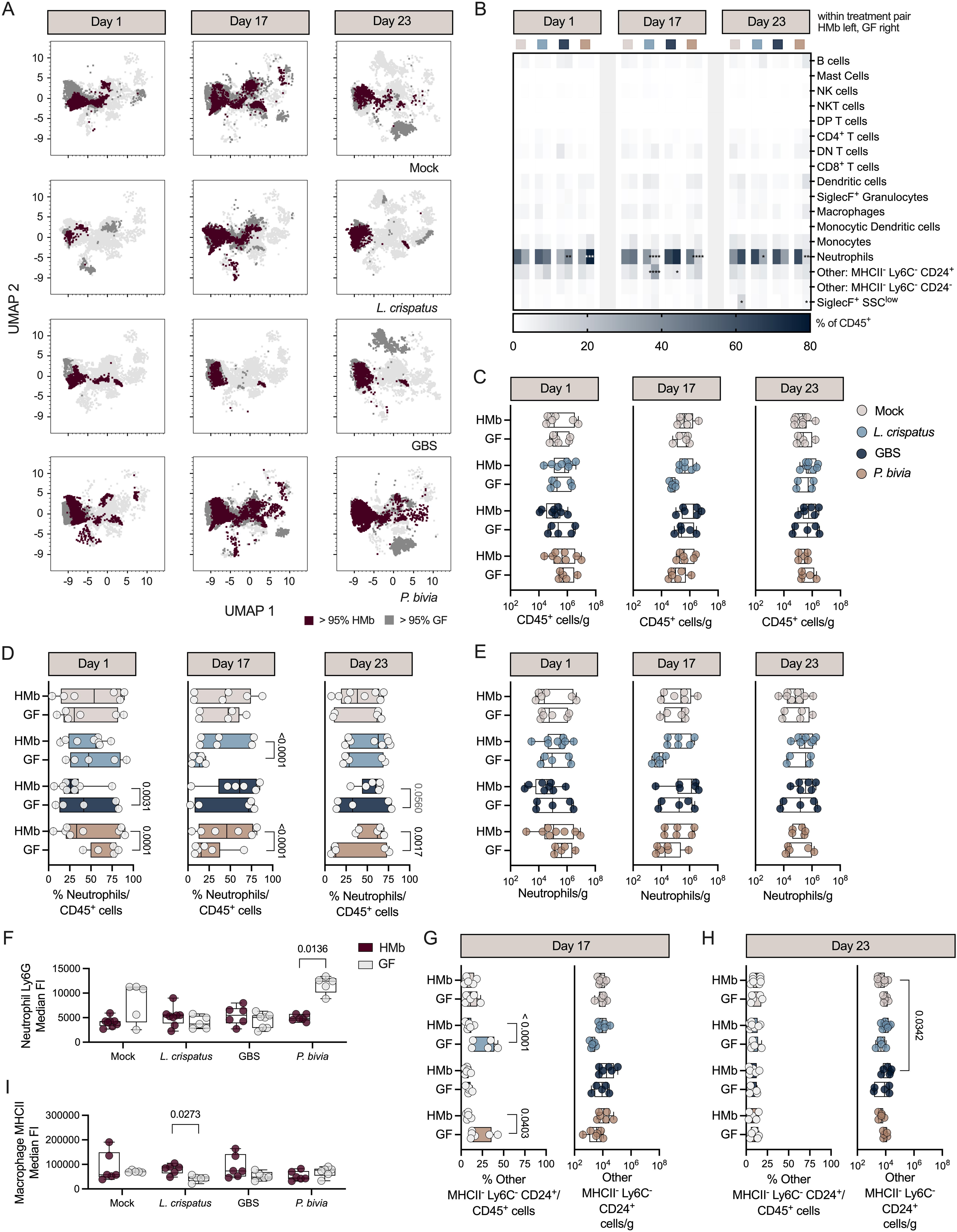
Vaginal tract immune profiles following vaginal inoculation with exogenous microbes. **A**) UMAPs showing populations enriched in HMb or GF mice under each condition within each time point. **B**) Heatmap of major vaginal immune cell types as a proportion of CD45^+^ cells at day 1, day 17, and day 23 post-first inoculation within treatment (column: Mock, *L. crispatus*, *GBS*, and *P. bivia* from left to right). Within each column, HMb mice are on the left and GF on the right. **C**) Absolute counts of CD45^+^ immune cells per gram of vaginal tissue. Vaginal neutrophils as **D**) a proportion of CD45^+^ immune cells and **E**) counts per gram of tissue. **F**) Comparison of median fluorescence intensity (FI) of Ly6G on day 23 neutrophils. Vaginal populations categorized as “Other: MHCII^-^ Ly6C^-^ CD24^+^” cells as a proportion in CD45^+^ immune cells (left) or counts per gram of tissue (right) at days **G**) 17 and **H**) 23. **I**) Comparison of median fluorescence intensity (FI) of macrophage MHCII on day 17. Plots were generated by UMAP dimensional reduction and Phenograph clustering methods showing clusters attributed to HMb or GF mice via T-REX (A). Heatmap shows median values (*n*=5-8)(B), symbols represent individual mice (*n*=5-8) (C-H). Data were analyzed by T-REX (A), two-way ANOVA with Sidaks multiple comparisons test on proportions of CD45+ cells (B-E, G-H), and multiple Mann-Whitney with two-stage step-up (Benjamini, Krieger, and Yekutieli; FDR = 0.05)(F, I). \**P*<0.05, \*\**P*<0.01, \*\*\**P*<0.001, \*\*\*\**P*<0.0001. (*) denotes comparison between HMb and GF mice within the timepoint and treatment group. Comparisons to mock within HMb or GF lines are depicted in Fig. S6. All other significant *P*-values are shown in black, *P*-values <0.1 are shown in grey. DN = double negative for CD4 and CD8, DP = double positive for CD4 and CD8.

### Uterine Siglec-F^+^ granulocyte frequencies distinguish GF and HMb mice responses to human vaginal bacteria

The most prevalent uterine immune cell populations were Siglec-F^+^ granulocytes followed by CD24^+^ myeloids, with distinct frequencies and expression in GF and HMb mice across timepoints and treatment groups (**Fig. 6A-B**). Total CD45^+^ cells normalized to tissue weights were similar between GF and HMb mice except for increased CD45^+^ counts in GBS-treated GF mice compared with GBS-treated HMb and mock-treated GF groups at day 1 (**Fig. 6C**). Proportionally, Siglec-F^+^ granulocytes were more abundant in HMb mice one day after initial challenge with *L. crispatus* and *P. bivia* and in all three bacterial treatments one day after second challenge (**Fig. 6D**). However, GBS-treated GF mice displayed elevated Siglec-F^+^ cell counts compared to HMb mice and mock-treated GF counterparts only after initial exposure (**Fig. 6E**). While differences in NK cell, CD24^+^ myeloid, and neutrophil frequencies were observed between GF and HMb mice between discrete timepoints and treatment groups (**Fig. 6B**), these differences did not translate to altered cell counts (**Fig. 6F-H**). Although a less prevalent immune cell subset, Siglec-F^+^, SSC^low^ granulocytes were more abundant in the uterus of GF than HMb mice in the GBS-treated group at day 1 and the *P. bivia*-treated group at day 23 (**Fig. 6I**). Additional significant uterine differences were identified when analyzed by treatment status (**Fig. S6B**).

**Figure 6.**
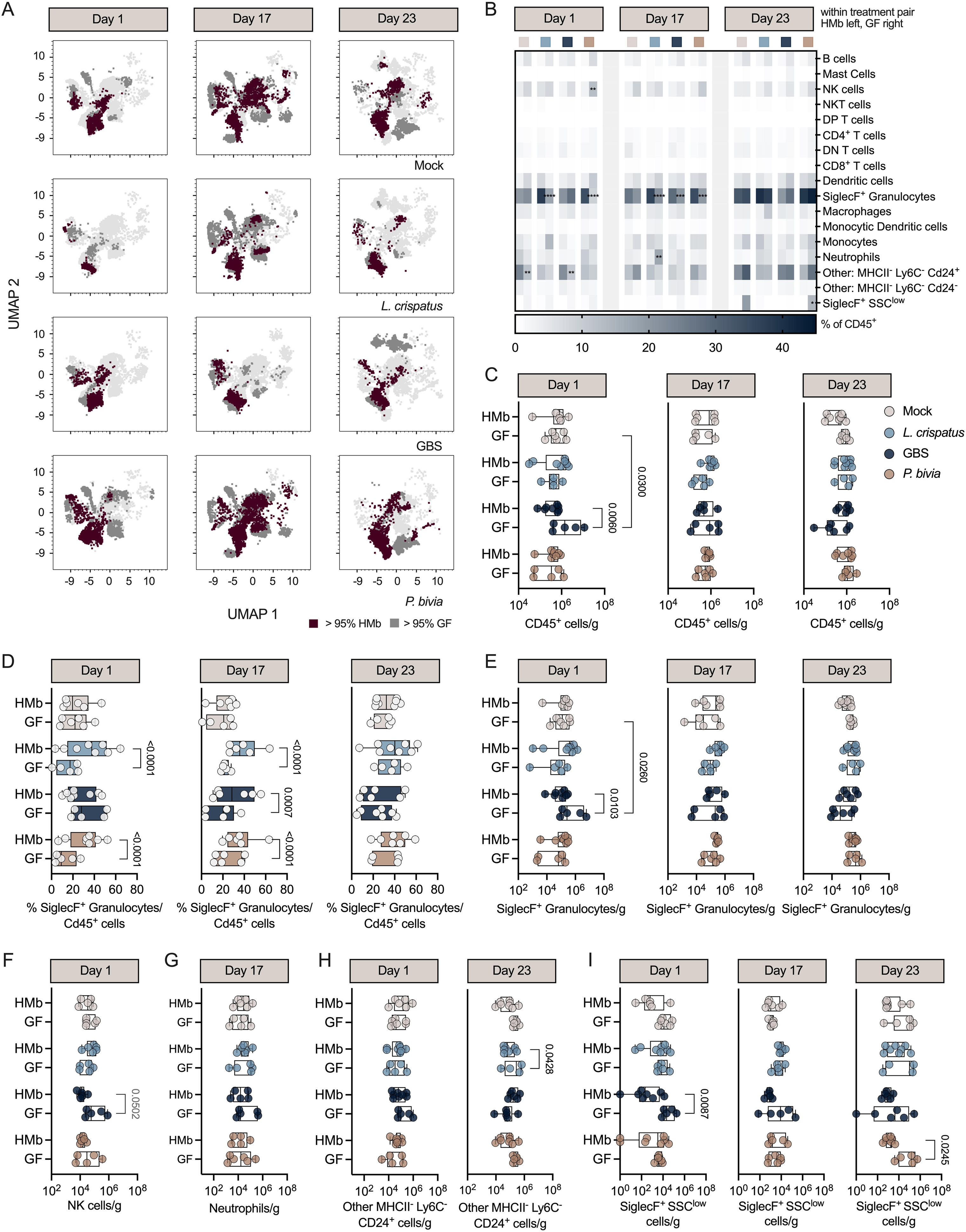
Uterine immune profiles following vaginal inoculation with exogenous microbes. **A**) UMAPs showing populations enriched in HMb or GF mice under each condition within time point. **B**) Heatmap of major uterine immune cell types as a proportion of CD45^+^ cells within treatment (column: Mock, *L. crispatus*, *GBS*, and *P. bivia* from left to right). Within each column, HMb mice are on the left and GF on the right. **C**) Absolute counts of CD45^+^ immune cells per gram of uterine tissue. **D**) Proportion of Siglec F^+^ granulocytes of CD45^+^ immune cells. Absolute counts **E**) Siglec F^+^ granulocytes, **F**) day 1 NK cells, **G**) day 17 neutrophils, **H**) day 1 and day 23 other MHCII- Ly6C- CD24- cells, and **I**) and Siglec F^+^ SSC low cells as counts per gram of tissue. Plots were generated by UMAP dimensional reduction and Phenograph clustering methods showing clusters attributed to HMb or GF mice via T-REX (A). Heatmap shows median values (*n*=5-8), (C-E) symbols represent individual mice (*n*=5-8) (B). Data were analyzed by T-REX (A) or two-way ANOVA with Sidaks multiple comparisons test (B-I). \**P*<0.05, \*\**P*< 0.01, \*\*\**P*< 0.001, \*\*\*\**P*<0.0001. (*) denotes comparison between HMb and GF mice within the timepoint and treatment group. Comparison to mock within HMb or GF lines depicted in Fig. S6. All other significant *P*-values are shown. DN = double negative for CD4 and CD8, DP = double positive for CD4 and CD8.

Because estrous stage influences reproductive immune profiles[32], we measured serum estrogen and progesterone as a proxy for estrous stage, expressed as an estrogen to progesterone (E:P) ratio. E:P ratios were not significantly different between HMb and GF groups except for day 23 in the *P. bivia* treatment group (**Fig. S7A-C**), indicating estrous stages were evenly distributed across groups. Furthermore, correlations between E:P ratios and reproductive tract immune cell metrics were not consistently observed across mouse line and treatment groups (**Fig. S7D-O**), supporting that mouse line-specific immune differences were not likely driven by estrous stage.

### Vaginal inoculation resolves splenic B cell subset differences between GF and HMb mice

While other mucosal sites have been linked to systemic inflammation, the extent to which reproductive immune responses have systemic implications is less clear[11,33]. To determine the effect of vaginal inoculation on the systemic immune profile, spleens were harvested alongside reproductive tissues (**Fig. 3A**). As expected, B and T cells were the predominant immune cells in both HMb and GF mice (**Fig. 7A**). B cells made up a greater proportion in GF mice compared with HMb in all treatment groups at day 1; a phenotype which was only retained in *L. crispatus-* and *P. bivia*-treated groups at later timepoints (**Fig. 7B**). Total splenic levels of CD45^+^ cells were similar across groups, except for an expanded number in the GF mice compared with HMb mice one day following second exposure to *L. crispatus* (**Fig. 7C**). Within B cell subsets, GF mice showed increased frequency of CD44^+^ populations that were also either CD62L^+^ or CD62L^-^, most consistently one day after primary or secondary inoculation (**Fig. 7D**). However, these differences seldom corresponded with significant increase in total cell counts (**Fig. 7E-F**). Following secondary exposure (day 17), GBS treatment was the only condition with comparable levels of B cell CD62L between GF and HMb mice (**Fig. 7G-H**). Several additional significant splenic differences were detected when analyzed by treatment status (**Fig. S8**).

**Figure 7.**
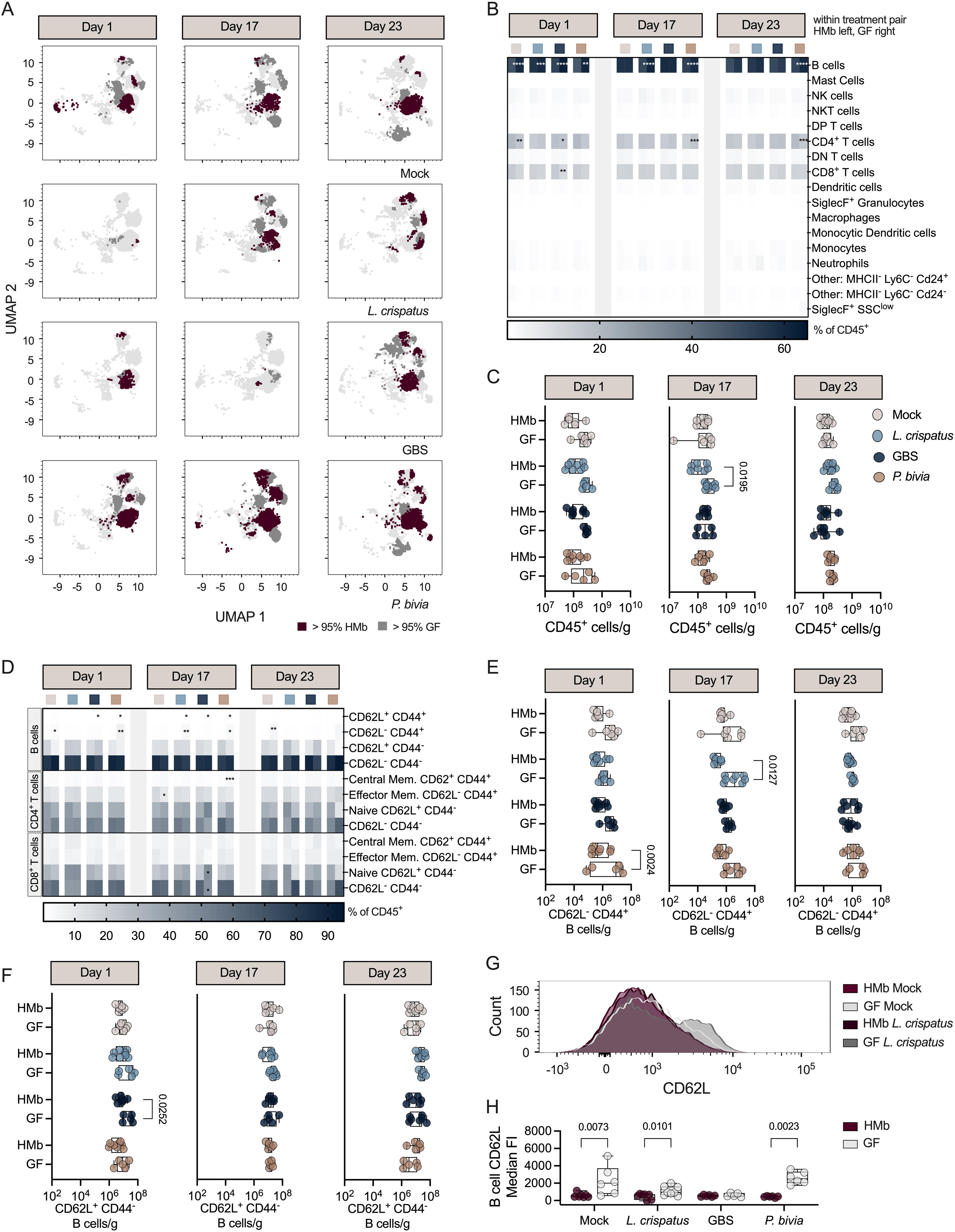
Splenic profiles following vaginal inoculation with exogenous microbes. **A**) UMAPs showing populations enriched in HMb or GF mice under each condition. **B**) Heatmap of major splenic immune cell types as a proportion of CD45^+^ cells within treatment (column: Mock, *L. crispatus*, *GBS*, and *P. bivia* from left to right). Within each column, HMb mice are on the left and GF on the right. **C**) Absolute counts of CD45^+^ immune cells per gram of splenic tissue. **D**) Heatmap of subpopulations as a proportion of their parent cell type. Counts per gram of tissue of **E**) CD62L^-^ CD44^+^ B cells and **F**) CD62L^+^ CD44^+^ B cells. **G**) Histogram of fluorescence intensity of B cell CD62L on day 17. **H**) Comparison of median fluorescence intensity (FI) of B cell CD62L between HMb and GF mice on day 17. Heatmap shows median values (*n*=5-8) (A, D), symbols represent individual mice (*n*=5-8) (C, E, F, H), and curves represent one mouse per group in a representative experiment (G). Data were analyzed by T-REX (A), two-way ANOVA with Sidaks multiple comparisons test (B-F), and multiple Mann-Whitney with two-stage step-up (Benjamini, Krieger, and Yekutieli; FDR = 0.05)(H). \**P*<0.05, \*\**P*<0.01, \*\*\**P*<0.001, \*\*\*\**P*<0.0001. (*) denotes comparison between HMb and GF mice. Comparison to mock within HMb or GF lines depicted in Fig. S8. All other significant *P*-values are shown. DN = double negative for CD4 and CD8, DP = double positive for CD4 and CD8.

## DISCUSSION

Although growing clinical evidence links the vaginal microbiota to women’s health outcomes, our understanding of the functional relationships underlying these associations, and subsequent therapeutic development, remain hindered by the lack of complex model systems that reflect the human vaginal mucosa-microbiota interface. *In vitro* tools such as vagina-on-a-chip and organoid models are emerging[34,35], yet none fully capture the physiological and immunological complexity of a living organism. Consistent with prior attempts[21,23–26], human vaginal *Lactobacillus* spp. failed to establish persistent colonization in GF mice at either vaginal or gastrointestinal sites in our models. In both HVM and HVML lines, additional taxa were detected in murine samples that were not detected in the pooled human or isolate inocula. Whether these taxa were present in the inocula at levels below detection by sequencing, or whether these represent organisms that invaded the isolators during animal handling, was not determined. While we did not synchronize estrus or supply exogenous estrogen, prior work has determined that exogenous supplementation prolongs *L. crispatus* colonization by only one or two days before eventual clearance[23]. Vaginal *L. crispatus* strains exhibit increased copies of glycogen metabolizing genes compared with gut-derived strains[36]; however, glycogen supplementation does not improve murine colonization[23] despite a modest positive correlation between *L. crispatus* and lactic acid concentrations, suggesting the potential for *in vivo* fermentation[24]. Vaginal *Lactobacillus* spp. tend to rely on exogenous cysteine[37] or fatty acids[38], and some species may be inhibited by host-derived long-chain fatty acids[39]. Whether bacterial metabolic requirements and/or host antimicrobial or immune features prevent human vaginal *Lactobacillus* spp. from persistently colonizing mice remains an unanswered question.

Germ-free models provide unparalleled insight into the role of the microbiota in shaping immune development and function. GF mice exhibit distinct circulating, splenic, and mucosal immune populations compared with conventional mice, including reduced antigen-presenting cells, altered T cell function and differentiation, and increased proportions of splenic B cells[40,41]. Comparing GF mice to colonized mice at baseline, we observed increased proportions of splenic B cells and reproductive tract naïve CD4^+^ T cells, as well as reduced proportions of vaginal neutrophil and uterine Siglec-F^+^ granulocyte subsets. Siglec-F^+^ cells, marked by high SSC, F4/80^+^ and low MHC-II expression, represented the most abundant uterine immune cell population in both colonized and GF animals. Although not well-characterized, similar Siglec-F^+^ cells has been described in previous studies[42–44] and may represent eosinophils or other granulocytes containing eosin-positive granules and multilobed nuclei[42]. Whether this population directly contributes to host-microbe interactions, or indirectly through epithelial turnover or tissue physiology[42,44], remains to be determined. Neutrophils were the predominant immune cell type in vaginal and cervical tissues and tended to be less frequent in GF compared to colonized mice, suggesting that microbial stimuli contribute to their recruitment in addition to the influence of estrous cycling[32]. Overall, reproductive immune cell proportions in human microbe exposed lines (HVM, HVML, and HMb) more closely resembled GF than conventional mice, potentially reflecting host-specific immune maturation by native microbiota, as previously reported in gut models[45]. Nevertheless, immune cell populations, although distinct between tissues, were relatively similar between GF and colonized mice, supporting microbial cues as only a modest determinant of immune cell populations in reproductive tract tissues. As an important limitation, we did not assess immune cell activation or function beyond surface marker expression; therefore, additional microbial influences on reproductive mucosal immunity may remain unidentified.

Using GF mice, we assessed the effects of health- and risk-associated human vaginal bacteria on the naïve vaginal mucosa. Consistent with *in vitro* observations of anti-inflammatory activity[46], treatment of GF mice with two doses of *L. crispatus* resulted in reduced vaginal neutrophil proportions and macrophage MHC-II expression. However, increased proportions of a vaginal CD24^+^ myeloid population at this same timepoint may indicate a shift in less differentiated myeloid progenitor populations[47]. In contrast, GBS, known to stimulate neutrophil recruitment and Type 17 responses in conventional mouse models[16,48,49], induced elevated uterine immune cell counts following primary exposure in GF mice. This response was primarily driven by Siglec-F^+^ cells (both high- and low-SSC) and NK cells. Furthermore, GBS-mediated reductions in splenic B cell CD62L expression to levels seen in HMb mice support its capacity to stimulate local innate and systemic adaptive immunity in the absence of other microbial signals. In conventional mice, *P. bivia* has not been shown to change vaginal, uterine, or splenic immune populations[15]. Similarly, we observed minimal effects of *P. bivia* on immune profiles in either GF and HMb mice, except for increased numbers of activated (CD44^+^) splenic B cells following primary exposure and increased Ly6G expression on vaginal neutrophils one week after secondary exposure, both in GF mice. Although the limited immune responses to these risk-associated bacteria may reflect the frequently asymptomatic nature of vaginal colonization in women, these findings should be interpreted with caution. Most experiments included relatively small sample sizes (*n*=4-6), and substantial intergroup variability was observed, potentially reflecting the lack of estrous stage synchronization; both factors limit statistical power. Moreover, it remains possible that these non-native organisms lack the capacity to stimulate mouse immune responses, preventing translation of findings to humans.

In summary, we demonstrate that human vaginal *Lactobacillus* spp. fail to establish persistent colonization in GF mice, suggesting that factors beyond microbial competition contribute to colonization resistance in this model. Future studies integrating comparative genomics, transcriptomics, and metabolic modeling of human vaginal *Lactobacillus* strains with endogenous murine strains, such as *L. murinus*[21], may help identify or engineer human-derived strains with enhanced fitness in mice. We further demonstrate that the reproductive tract of adult GF females exhibits alterations in both innate and adaptive immune cell populations, consistent with findings in the gut and systemic immune compartments and supporting a role for microbial stimuli in shaping reproductive mucosal immunity. Collectively, this work builds a platform to discover functional effects of vaginal microbes at the mucosa *in situ* while also highlighting the persistent challenges of using murine models to study human vaginal host-microbe interactions.

## ACKNOWLEDGEMENTS

We are grateful to all human participants involved in this study. We thank the BCM Center for Comparative Medicine and vivarium staff for assistance with murine husbandry and model development. We are grateful for the BCM Cytometry and Cell Sorting Core and specifically the assistance of Joel M. Sederstrom, Padmini Narayanan and Claude Chew and helpful discussions for flow cytometry design and analyses.

## FUNDING SOURCES

This work was supported by the Cytometry and Cell Sorting Core at Baylor College of Medicine with funding from the CPRIT Core Facility Support Award (CPRIT-RP180672) and NIH grants (CA125123 and RR024574). The BCM Center for Metagenomics and Microbiology Research, supported by BCM internal funds, and the Texas Medical Center Digestive Diseases Center, with funding from the NIH (DK056338), were also important resources for this study. MEM, HB, JJZ, SO, and VME were supported by NIH F31 training grants (AI167538, HD117458, DK136201, HD111236, AI167547), as well as a NIH TL1 training grant to SO (DK147564) and NIH T32 training grant to HB (AI055449). Studies were supported by a BCM faculty seed award, Burroughs Wellcome Fund Next Gen Pregnancy Initiative (NGP10103), and NIH awards R01 (DK128053), U19 (AI157981), and R21 (AI173448) to K.A.P.

## AUTHOR CONTRIBUTIONS

Conceptualization – MEM, KAP; Data curation – MEM; Funding acquisition – KAP; Investigation – MEM, LO, HB, CN, JJZ, SO, CS, ZAH, ABL, VME, KR, MHS, RP, CKA, BJ, FGC, CC; Methodology – MEM, AAM, AFC, SFW, KAP; Resources – SFW; Visualization – MEM; Writing - original draft – MEM, LO, KAP; and Writing - review & editing – all authors.

## DECLARATION OF COMPETING INTEREST

Authors declare that they have no competing interests.

## ABBREVIATIONS

HMb: Humanized microbiota mice
HVM: Humanized vaginal microbiota mice
HVML: Humanized vaginal microbiota-*Lactobacillus* mice
GF: Germ-free

## Notes

### Competing Interest Statement

The authors have declared no competing interest.

