## Supplemental Figures 1-8, Supplemental Table 3, and Table S1, S2, and S4 captions for "Local and systemic immune responses following challenge with human vaginal bacteria in gnotobiotic and germ-free mice"

**Contents:**

Supplemental Figures 1-8

Captions for Supplemental Table 1-2, 4

Supplemental Table 3

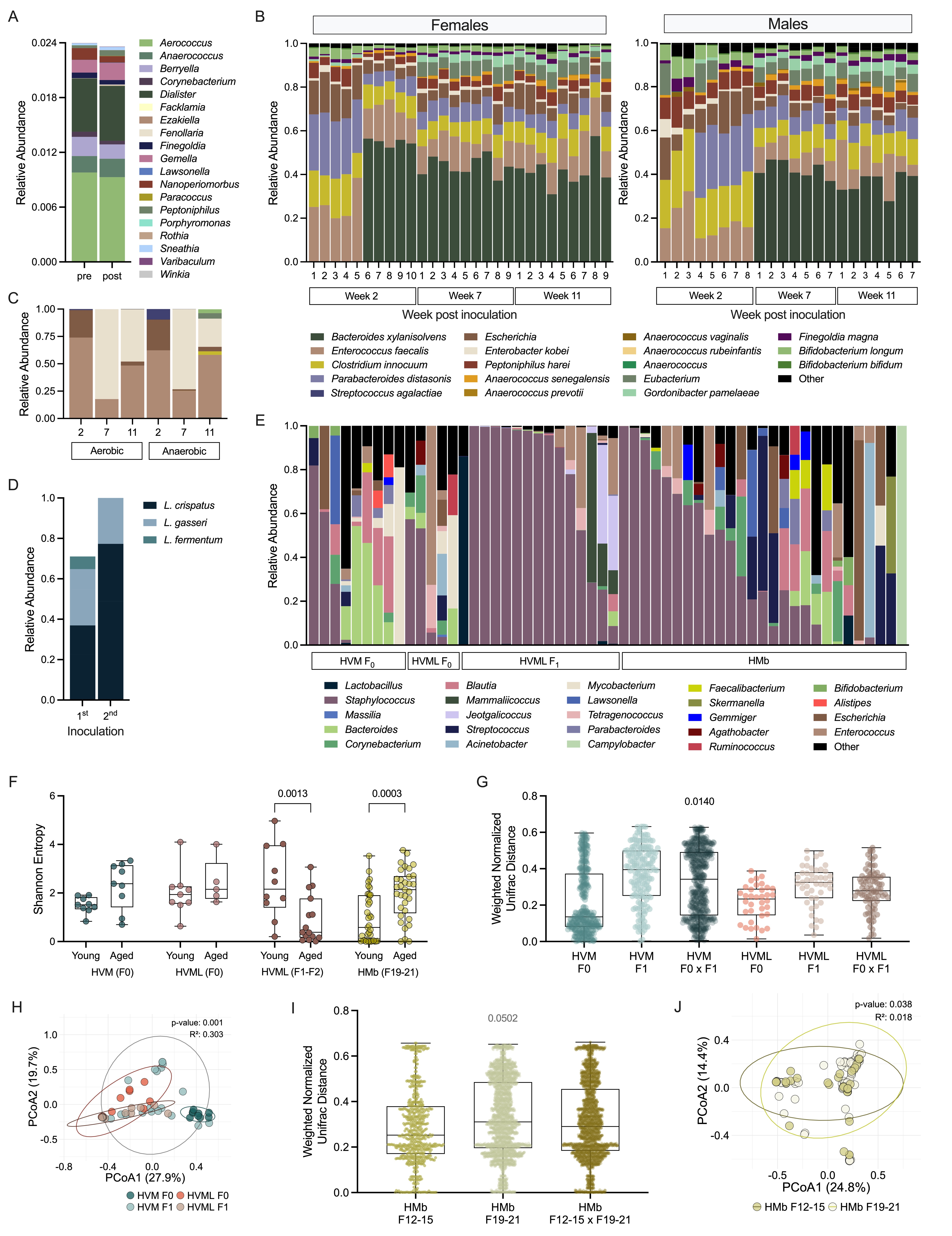

**Supplemental Figure 1.** **Vaginal bacterial compositions proceeding inoculation of GF mice with human vaginal microbial consortia. A**) Breakdown of inoculum specifying additional genera in “Other” taxa category of HVM inoculum shown in Fig. 1B. **B**) Fecal microbial composition of female and male HVM mice at weeks 2, 7, and 11 (*n*= 7-10). **C**) Sequenced plate washes from HVM vaginal swab cultivation (*n*= 9-10) in both aerobic and anaerobic conditions using the same taxa legend as in (B). **D**) Breakdown of *Lactobacillus* and *Limosilactobacillus* in HVML inoculum shown in Fig. 1B. **E**) Relative abundances of vaginal taxa in aged (40-68 weeks) mice in HVM, HVML, and HMb lines (*n*= 9, 20, 27). **F**) Shannon entropy across young and aged mice within founder (F0) (aged HVM *n*= 9; aged HVML *n*= 5) and F1generations (young HVML *n*=10; aged HVML *n*= 15), or generations 19-21 for HMb mice (young *n*= 37, aged *n*=33). **G**) Weighted normalized unifrac distances of HVM and HVML mice within and across founder (F0) and F1 (young HVM n= 19) generations. **H**) Bray-Curtis PCoA of vaginal microbial communities for young F0 and F1 HVM (*n*= 9, week 11) and HVML (*n*= 9, week 4) mouse lines. **I**) Weighted normalized unifrac distances of HMb mice within and across earlier (F12-15, *n*= 37) and more recent (F19-21, *n*= 78) generations. **J**) Bray-Curtis PCoA of microbial communities of mid (F12-15) and late (F19-21) generations. Each bar or symbol represents a dose of inoculum (A, D), a single mouse (B, E-F, H, J), or pairwise comparison between mice within or between groups (G, I). Bars represent the mean relative abundance of each taxon in pooled plate washes from individual mouse vaginal swabs at a given timepoint (C). Data were analyzed by Two-way ANOVA with Šídák's multiple comparisons test (F), PERMANOVA using weighted normalized unifrac distances (G, I) or Bray-Curtis distances (H, J). Significant *P*-values are shown in black, *P*-values <0.1 are shown in grey.

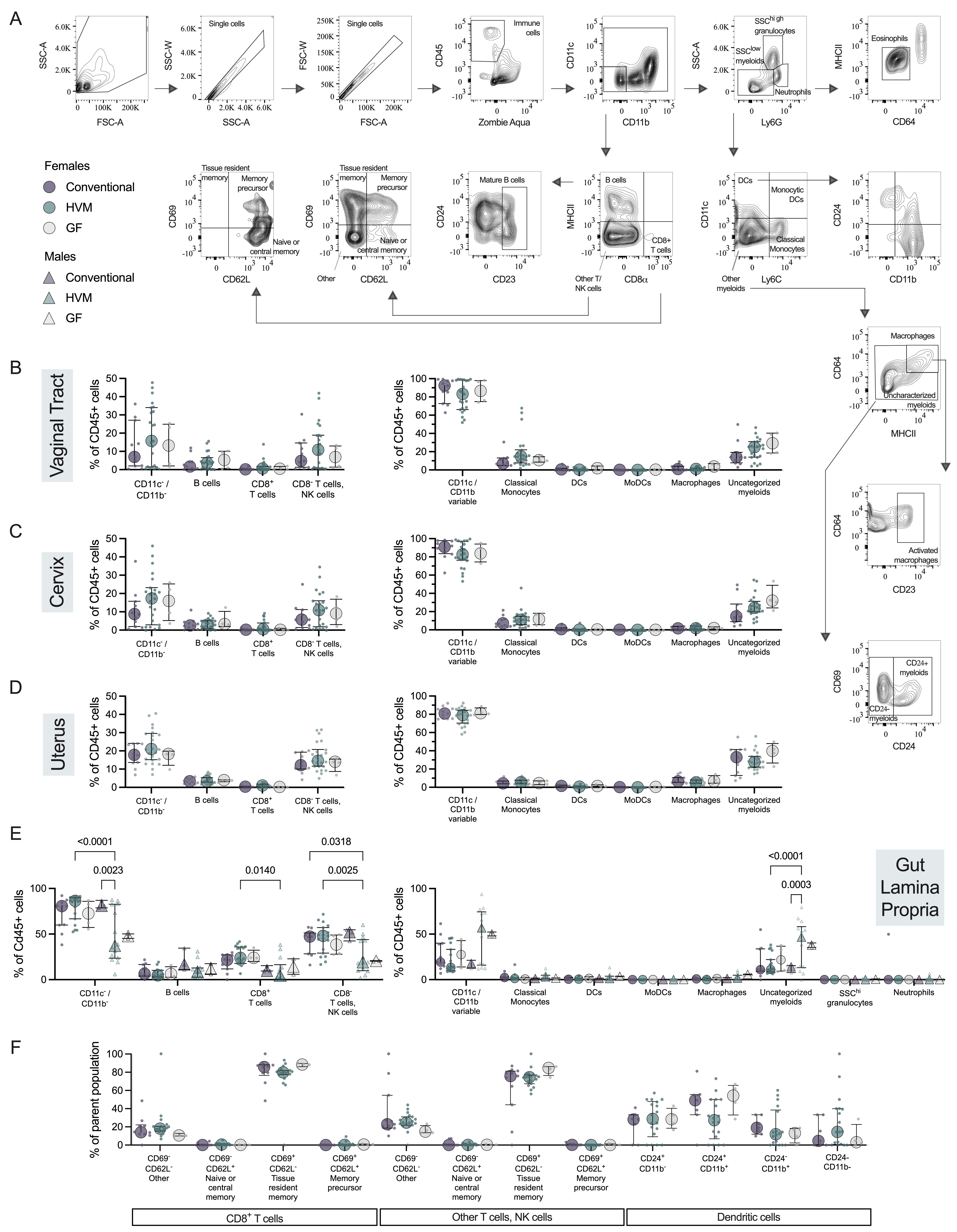

**Supplemental Figure 2. Additional immunological differences between conventional, HVM, and GF mice at primary cell population and subpopulation levels.** Conventional, HVM, and GF murine tissues were assessed by flow cytometry at baseline. **A**) Gating strategy applied to all tissues using a representative uterine sample. **B**) Vaginal lymphoid and myeloid cell subsets out of live CD45^+^ cells. **C**) Cervical lymphoid and myeloid cell subsets out of live CD45^+^ cells. **D**) Uterine lymphoid and myeloid cell subsets out of live CD45^+^ cells. **E**) Gut lamina propria lymphoid (left) and myeloid (right) cell subsets out of live CD45^+^ cells. **F**) Breakdown of CD8^+^ T cells, other CD8^-^ lymphoids, and dendritic cell subsets as a percent of the parent population in lamina propria. Data showing conventional (*n*=11 female, *n*=11 male), HVM (*n*=19 female, *n*=14 male), and GF (*n*=4 female, *n*=2 male) mice are shown (B-F). Males are shown as triangles and females as circles. Large symbols represent medians and smaller symbols represent individual mice. Interquartile ranges are shown. Data were analyzed by two-way ANOVA with Tukey’s multiple comparisons test assessing subsets of live CD45+ populations per tissue (B-F). Significant *P*-values are shown.

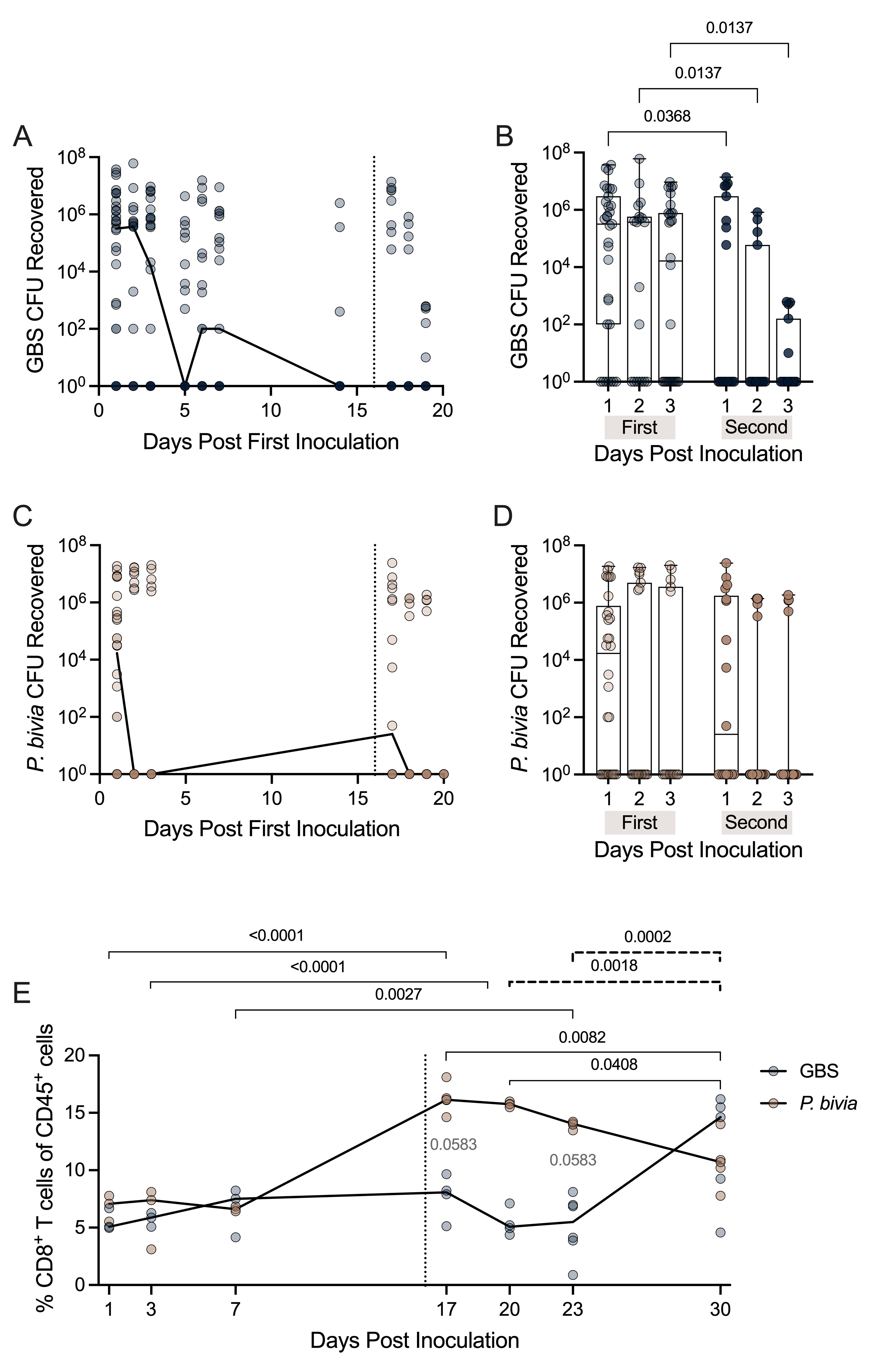

**Supplemental Figure 3: Vaginal burdens and immunological shifts after secondary exposure to exogenous microbes.** HMb mice were inoculated with GBS or *P. bivia* at day 0 and day 16. **A**) Vaginal GBS CFU recovered over the course of GBS challenge and **B**) comparison of vaginal GBS burdens at equivalent days post-first or second inoculation. **C**) Vaginal *P. bivia* CFU recovered over the course of *P. bivia* challenge and **D**) comparison of vaginal *P. bivia* burdens at equivalent days post-first or second inoculation. **E**) Proportions of splenic CD8^+^ T cells of CD45^+^ cells over the course of GBS and *P. bivia* exposure. Symbols represent individual mice for CFU (*P. bivia* *n*=15-30, GBS *n=*15-31)(A-D) and flow data (*P. bivia* *n*=3-5, GBS *n=*3-6)(E). Data in B and D are timepoints selected from A and C, respectively. Dotted line represents the second inoculation (A, C, E), boxplots show interquartile ranges (B, D). Experimental timepoints represent single experiments. Solid lines represent comparisons between *P. bivia* timepoints; dotted lines compare GBS timepoints (E). Data were analyzed by multiple Mann-Whitney two-stage step-up (Benjamini, Krieger, and Yekutieli; FDR = 0.05)(B, D) or two-way ANOVA with Tukey’s multiple comparisons test (E). Significant *P*-values are shown.

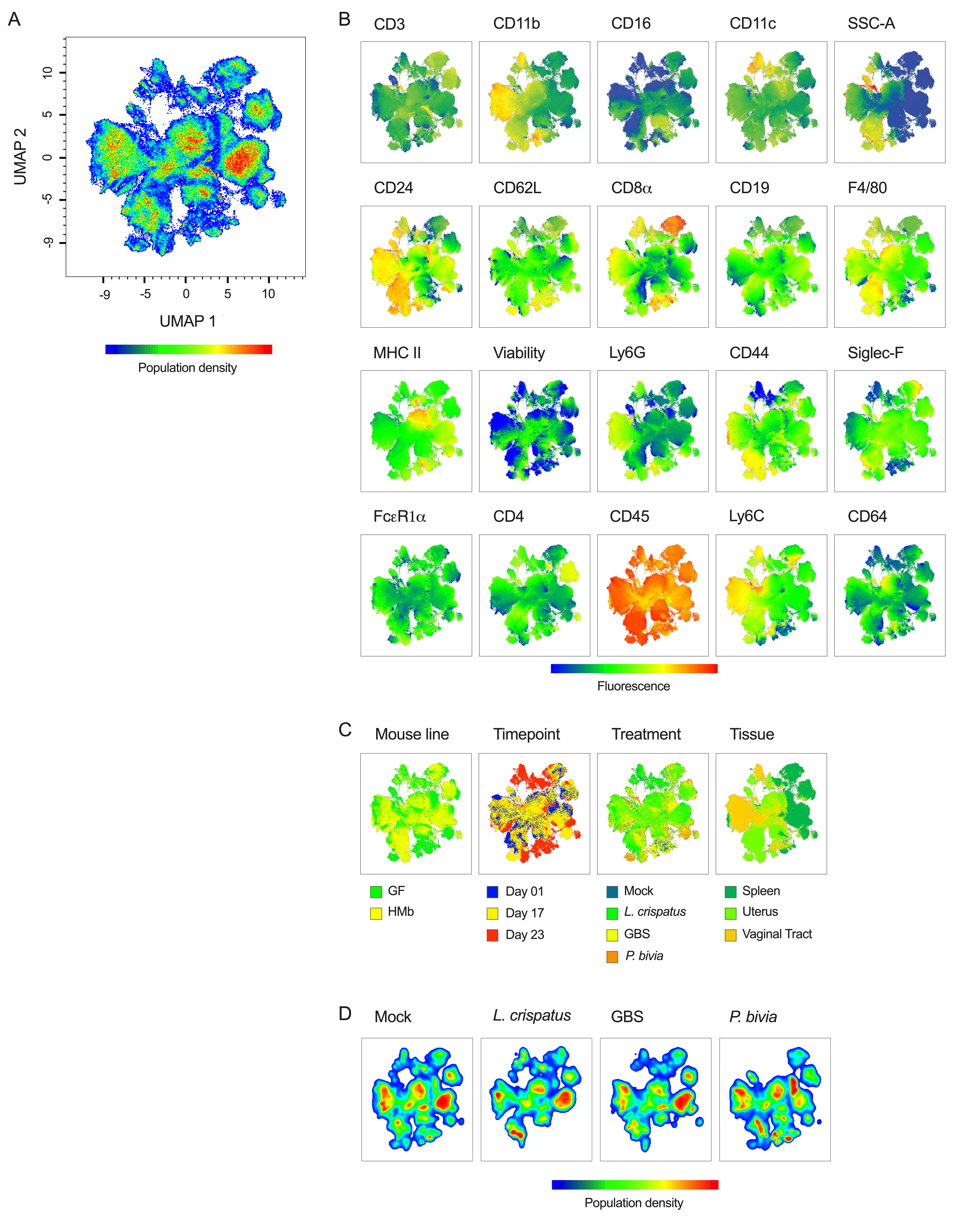

**Supplemental Figure 4 Marker expression in Phenograph clusters.** Data were subjected to dimensionality reduction using UMAP on binned live CD45^+^ representative subsets of all microbial colonization, treatment and timepoint conditions for all three tissues. **A**) UMAP heatmap of total cell densities across cell clusters. **B**) Marker expression levels of all 19 markers and SSC-A are shown via overlaid heatmap. **C**) Clustering of UMAP by mouse line, timepoint, treatment, or tissue. **D**) Separate UMAP per treatment condition. Plots were generated by UMAP dimensional reduction and Phenograph clustering methods.

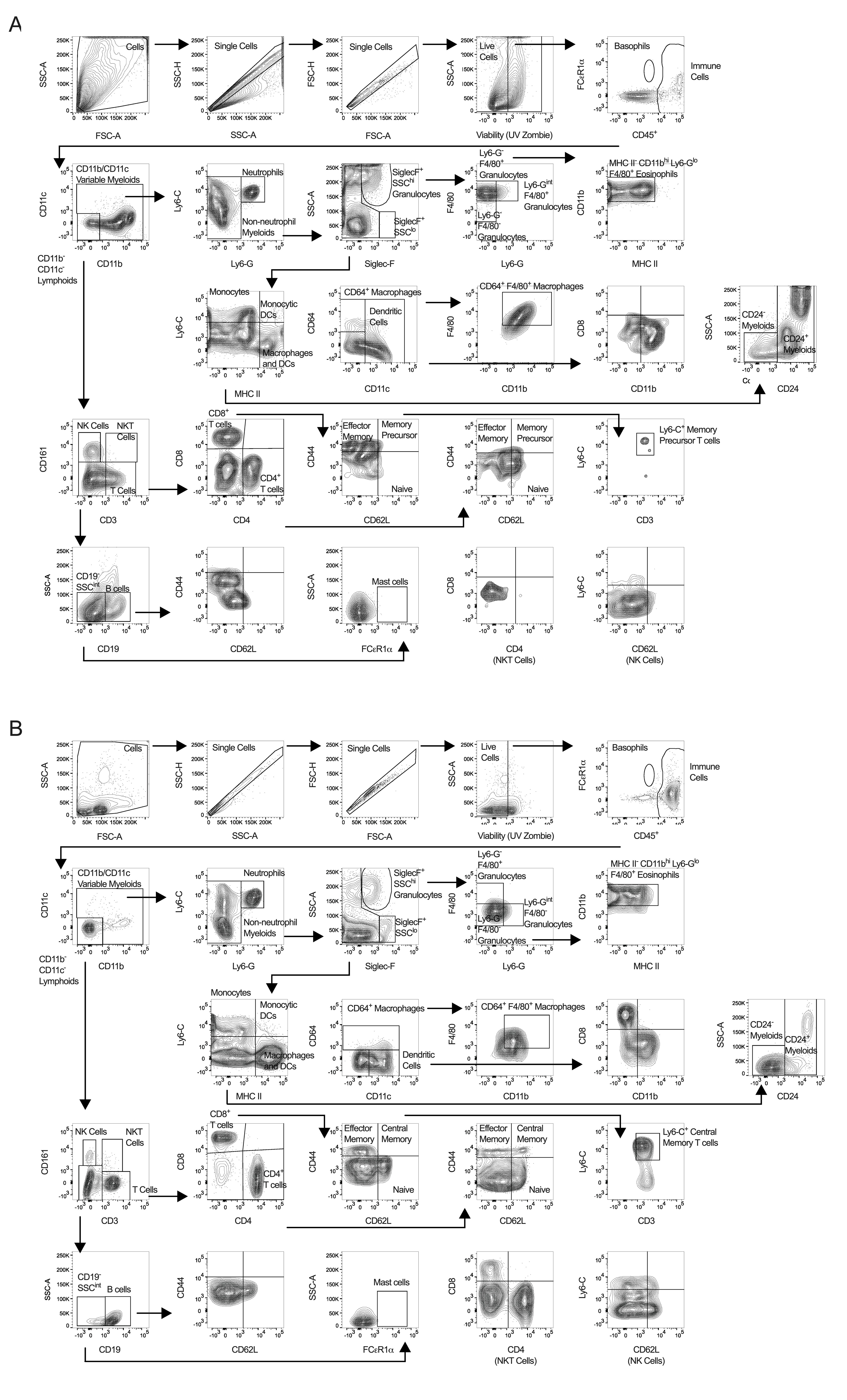

**Supplemental Figure 5. Gating strategy for challenge experiments.** Gating scheme and cell nomenclature on a representative **A**) uterus and **B**) spleen. The order of gating is specified in Supplemental Table 1.

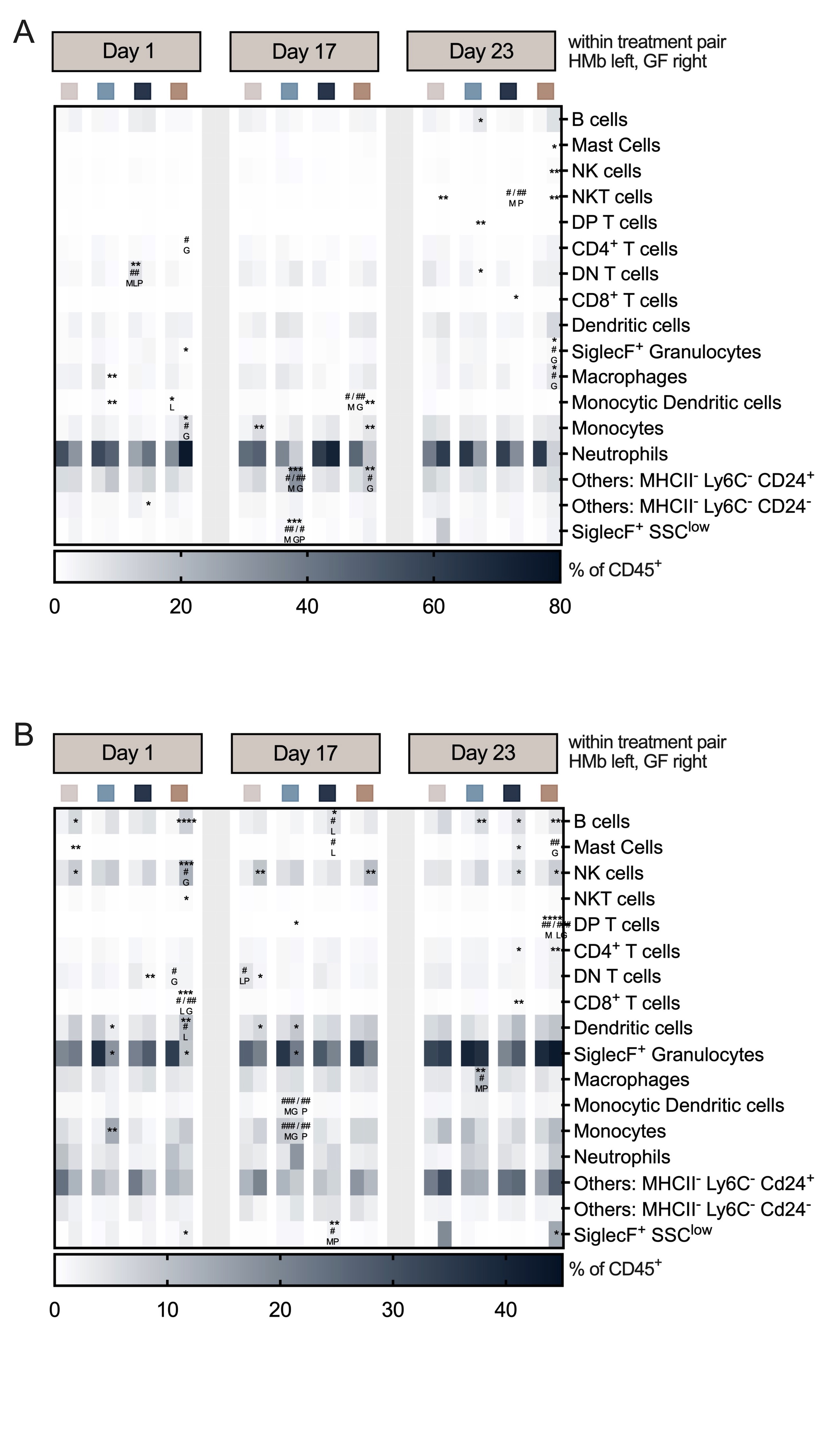

**Supplemental Figure 6: Reproductive tract comparisons within cell types.** Heatmap of major A) vaginal and B) uterine immune cell types as a proportion of CD45^+^ cells on days 1, 17, and 23 post first inoculation (column: Mock, *L. crispatus*, *GBS*, and *P. bivia* from left to right). Within each column, HMb mice are on the left and GF on the right. Data were analyzed by two-way ANOVA with Tukey's multiple comparisons test within each cell type. **P*<0.05, ***P*<0.01, ****P*<0.001, *****P*<0.0001. Within timepoint and cell type, (*) denotes comparison between HMb and GF mice; (#) denotes comparison to mock within HMb or GF line with one letter abbreviations (M: mock, L: *L. crispatus*, G: GBS, P: *P. bivia*) indicating the groups with the corresponding *P*-values. All significant *P*-values are shown. DN = double negative for CD4 and CD8, DP = double positive for CD4 and CD8.

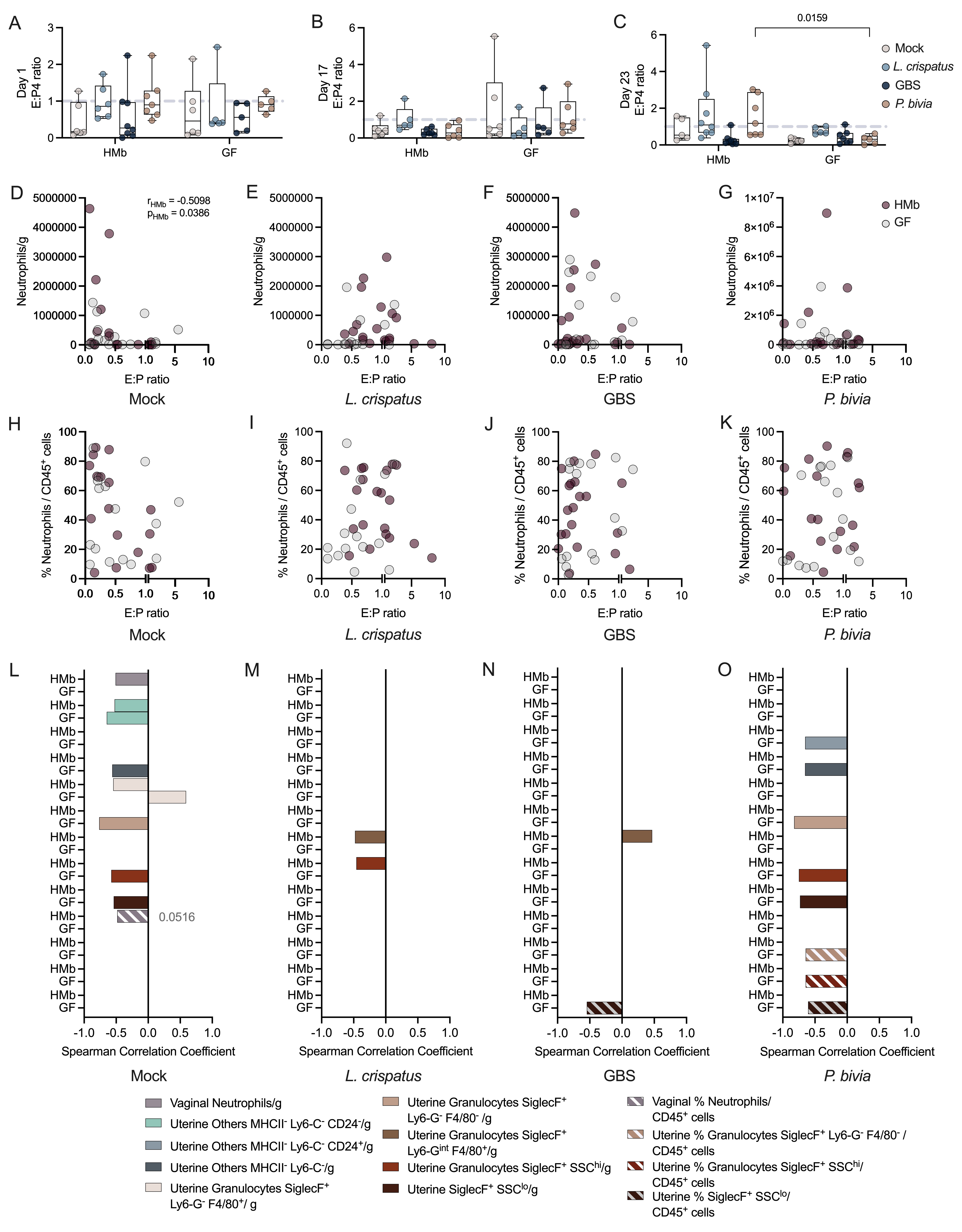

**Supplemental Figure 7: Hormonal influence on immunological shifts.** Serum estrogen to progesterone (E:P) ratios were calculated on **A**) day 1, **B**) day 17, and **C**) day 23 after initial inoculation. Correlation of absolute neutrophil counts in vaginal tissue against serum E:P ratio in **D**) mock, **E**) *L. crispatus*, **F**) GBS, and **G**) *P. bivia* treated mice combined across all timepoints. Correlations of vaginal neutrophil frequency (proportion of CD45^+^ cells) with serum E:P ratio in **H**) mock, **I**) *L. crispatus*, **J**) GBS, and **K**) *P. bivia* treated mice combined across all timepoints**.** Effect sizes of Spearman correlations between E:P ratio and prevalent myeloid cell populations in **L**) mock, **M**) *L. crispatus*, **N**) GBS, and **O**) *P. bivia* treated mice combined across all timepoints. Symbols represent individual mice, *n*=5-8 per treatment group at each timepoint (A-K). Bars indicate *r* values of Spearman correlations (L-O). Data were analyzed by two-way ANOVA and two-stage step-up (Benjamini, Krieger, and Yekutieli; FDR = 0.05)(A-C) or Spearman correlation (D-O). All significant *p*-values are shown in black (A-K). All significant comparisons are depicted (L-O) *P*-values <0.1 are shown in grey (L).

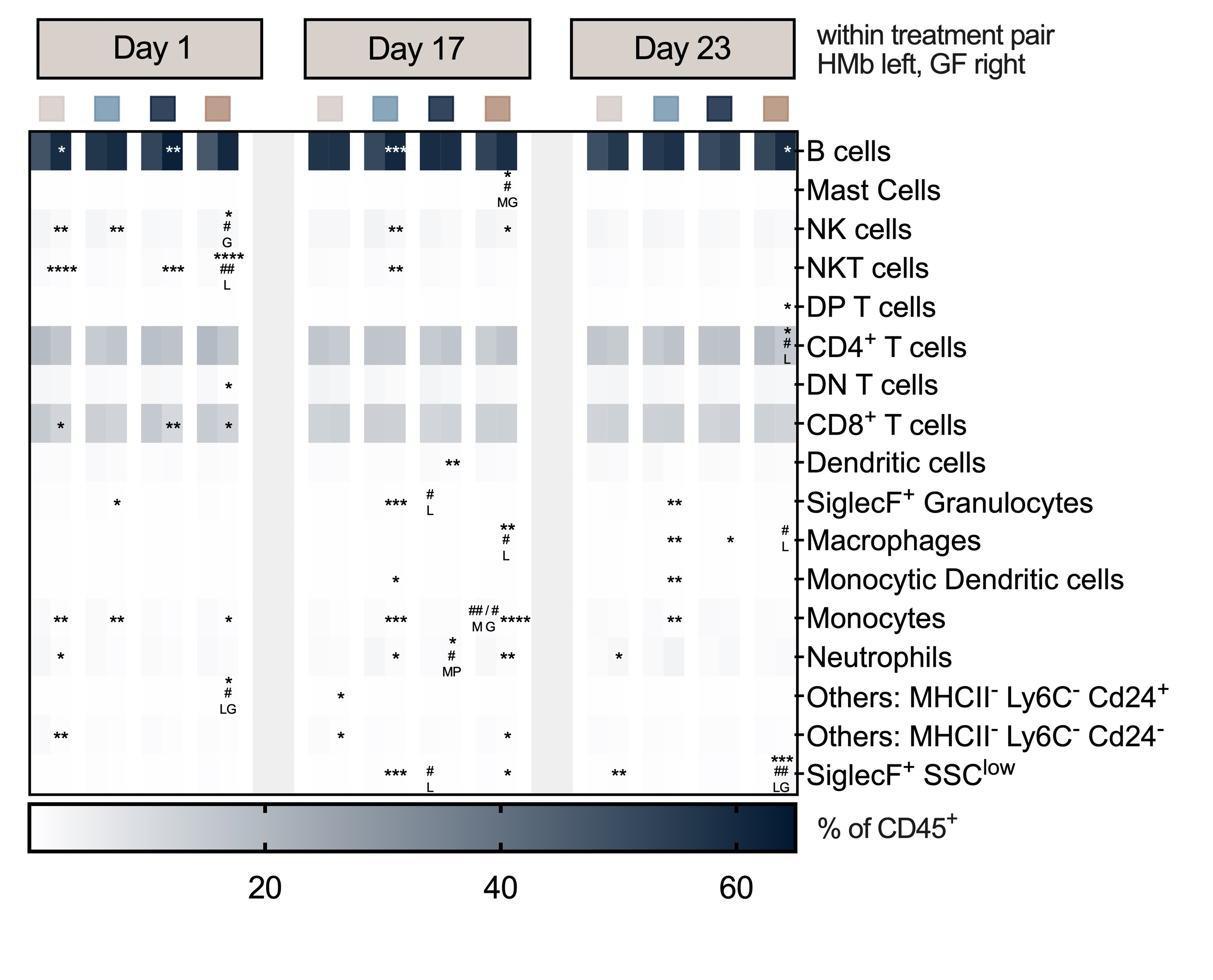

**Supplemental Figure 8: Splenic immune shift comparisons within cell types.** Heatmap of major splenic immune cell types as a proportion of CD45^+^ cells after each treatment (column: Mock, *L. crispatus*, *GBS*, and *P. bivia* from left to right). Within each column, HMb mice are on the left and GF on the right. Data were analyzed by two-way ANOVA with Tukey's multiple comparisons test. **P*<0.05, ***P*<0.01, ****P*<0.001, *****P*<0.0001. Within timepoint and cell type, (*) denotes comparison between HMb and GF mice; (#) denotes comparison to mock within HMb or GF line with one letter abbreviations (M: mock, L: *L. crispatus*, G: GBS, P: *P. bivia*) indicating the groups with the corresponding *P*-values. All significant *P*-values are shown. DN = double negative for CD4 and CD8, DP = double positive for CD4 and CD8.

**Supplemental Table 1: Antibody clones and concentrations used in flow cytometry experiments.** Antigen, fluorochrome, clone, and volumes used per sample in flow cytometry experiments characterizing HVM, GF, and conventional mice or HMb and GF mice.

**Supplemental Table 2: Enrichment scores for T-REX analysis.** Marker enrichment scores defining individual clusters differentially expressed by HMb or GF mice in each tissue, treatment, and timepoint.

**Supplemental Table 3. Immune population calls and associated gating scheme/marker identifiers.** Supplemental cell population identifiers and gating scheme in Supplemental Figure 5.

| Cell reference | Defining markers |
| --- | --- |
| Events | Count |
| Cells | Cells |
| Single cells | Cells/Single Cells |
| Single cells 2 | Cells/Single Cells/Single Cells 2 |
| Live cells | Live cells |
| Immune cells CD45+ | Live cells/CD45+ Immune Cells |
| CD11b CD11c variable myeloids | Live cells/CD45+ Immune Cells/CD11b CD11c Variable Myeloids |
| Myeloids: Neutrophils Ly6G+hi L6C+ hi | Live cells/CD45+ Immune Cells/CD11b CD11c Variable Myeloids/Neutrophils |
| Myeloids: Non-neutrophils Ly6Gint- and Ly6C variable | Live cells/CD45+ Immune Cells/CD11b CD11c Variable Myeloids/Non-neutrophil Myeloids |
| Myeloids: Granulocytes SiglecF+ SSChi | Live cells/CD45+ Immune Cells/CD11b CD11c Variable Myeloids/Non-neutrophil Myeloids/Siglec-F+ SSChi Granulocytes |
| Myeloids: Granulocytes SiglecF+ SSChi Ly6G- F4_80+ | Live cells/CD45+ Immune Cells/CD11b CD11c Variable Myeloids/Non-neutrophil Myeloids/Siglec-F+ SSChi Granulocytes/Ly6G- F4_80+ Granulocytes |
| Myeloids: Eosinophils Ly6G- F4_80- CD11b+ MHCII- | Live cells/CD45+ Immune Cells/CD11b CD11c Variable Myeloids/Non-neutrophil Myeloids/Siglec-F+ SSChi Granulocytes/Ly6G- F4_80- Granulocytes/MHCII- CD11bhi Ly6Glo F4_80+ Eosinophils |
| Myeloids: Eosinophils Ly6G- F4_80+ CD11b+ MHCII- | Live cells/CD45+ Immune Cells/CD11b CD11c Variable Myeloids/Non-neutrophil Myeloids/Siglec-F+ SSChi Granulocytes/Ly6G- F4_80+ Granulocytes/MHCII- CD11b+ Ly6Glo F4_80+ Eosinophils |
| Myeloids: Granulocytes SiglecF+ SSChi Ly6G- F4_80- | Live cells/CD45+ Immune Cells/CD11b CD11c Variable Myeloids/Non-neutrophil Myeloids/Siglec-F+ SSChi Granulocytes/Ly6G- F4_80- Granulocytes |
| Myeloids: Granulocytes SiglecF+ SSChi Ly6Gint F4_80+ | Live cells/CD45+ Immune Cells/CD11b CD11c Variable Myeloids/Non-neutrophil Myeloids/Siglec-F+ SSChi Granulocytes/Ly6Gint F4_80+ Granulocytes |
| Myeloids: SiglecF+ SSClo | Live cells/CD45+ Immune Cells/CD11b CD11c Variable Myeloids/Non-neutrophil Myeloids/Siglec-F+ SSClo |
| Myeloids: SiglecF- Non-neutrophils | Live cells/CD45+ Immune Cells/CD11b CD11c Variable Myeloids/Non-neutrophil Myeloids/Siglec-F- |
| Myeloids: MoDCs MHCII+ Ly6C+ | Live cells/CD45+ Immune Cells/CD11b CD11c Variable Myeloids/Non-neutrophil Myeloids/Siglec-F-/MHCII+ Ly6C+ moDCs |
| Myeloids: APCs MHCII+ Ly6C- | Live cells/CD45+ Immune Cells/CD11b CD11c Variable Myeloids/Non-neutrophil Myeloids/Siglec-F-/MHCII+ Ly6C- DCs and Macrophages |
| Myeloids: DCs CD11b- CD8- | Live cells/CD45+ Immune Cells/CD11b CD11c Variable Myeloids/Non-neutrophil Myeloids/Siglec-F-/MHCII+ Ly6C- DCs and Macrophages/Dendritic cells/CD11b- CD8- DCs |
| Myeloids: DCs CD11b- CD8+ | Live cells/CD45+ Immune Cells/CD11b CD11c Variable Myeloids/Non-neutrophil Myeloids/Siglec-F-/MHCII+ Ly6C- DCs and Macrophages/Dendritic cells/CD11b- CD8+ DCs |
| Myeloids: DCs CD11b+ CD8- | Live cells/CD45+ Immune Cells/CD11b CD11c Variable Myeloids/Non-neutrophil Myeloids/Siglec-F-/MHCII+ Ly6C- DCs and Macrophages/Dendritic cells/CD11b+ CD8- DCs |
| Myeloids: DCs CD11b+ CD8+ | Live cells/CD45+ Immune Cells/CD11b CD11c Variable Myeloids/Non-neutrophil Myeloids/Siglec-F-/MHCII+ Ly6C- DCs and Macrophages/Dendritic cells/CD11b+ CD8+ DCs |
| Myeloids: Dendritic cells CD11c+ CD64- | Live cells/CD45+ Immune Cells/CD11b CD11c Variable Myeloids/Non-neutrophil Myeloids/Siglec-F-/MHCII+ Ly6C- DCs and Macrophages/Dendritic cells |
| Myeloids: Macrophages F4_80+ CD11b+ CD11c var CD64+ | Live cells/CD45+ Immune Cells/CD11b CD11c Variable Myeloids/Non-neutrophil Myeloids/Siglec-F-/MHCII+ Ly6C- DCs and Macrophages/CD64+ Macrophages/F4_80+ Macrophages |
| Myeloids: Macrophages CD11c var CD64+ | Live cells/CD45+ Immune Cells/CD11b CD11c Variable Myeloids/Non-neutrophil Myeloids/Siglec-F-/MHCII+ Ly6C- DCs and Macrophages/CD64+ Macrophages |
| Myeloids: Monocytes MHCII- Ly6C+ | Live cells/CD45+ Immune Cells/CD11b CD11c Variable Myeloids/Non-neutrophil Myeloids/Siglec-F-/MHCII- Ly6C+ Monocytes |
| Myeloids: Others MHCII- Ly6C- | Live cells/CD45+ Immune Cells/CD11b CD11c Variable Myeloids/Non-neutrophil Myeloids/Siglec-F-/MHCII- Ly6C- |
| Myeloids: Others MHCII- Ly6C- CD24+ | Live cells/CD45+ Immune Cells/CD11b CD11c Variable Myeloids/Non-neutrophil Myeloids/Siglec-F-/MHCII- Ly6C-/CD24+ Myeloids |
| Myeloids: Others MHCII- Ly6C- CD24- | Live cells/CD45+ Immune Cells/CD11b CD11c Variable Myeloids/Non-neutrophil Myeloids/Siglec-F-/MHCII- Ly6C-/CD24- Myeloids |
| CD11b lo CD11c- Lymphoids | Live cells/CD45+ Immune Cells/CD11b- CD11c- Lymphoid Cells |
| Lymphoids: NKT cells CD3+ NK1.1+ | Live cells/CD45+ Immune Cells/CD11b- CD11c- Lymphoid Cells/CD3+ CD161+NKT cells |
| Lymphoids: NKT cells CD3+ NK1.1+ CD4- CD8+ | Live cells/CD45+ Immune Cells/CD11b- CD11c- Lymphoid Cells/CD3+ CD161+NKT cells/Q1: CD4- CD8+ |
| Lymphoids: NKT cells CD3+ NK1.1+ CD4+ CD8+ | Live cells/CD45+ Immune Cells/CD11b- CD11c- Lymphoid Cells/CD3+ CD161+NKT cells/Q2: CD4+ CD8+ |
| Lymphoids: NKT cells CD3+ NK1.1+ CD4+ CD8- | Live cells/CD45+ Immune Cells/CD11b- CD11c- Lymphoid Cells/CD3+ CD161+NKT cells/Q3: CD4+ CD8- NKT cells |
| Lymphoids: NKT cells CD3+ NK1.1+ CD4- CD8- | Live cells/CD45+ Immune Cells/CD11b- CD11c- Lymphoid Cells/CD3+ CD161+NKT cells/Q4: CD4- CD8- |
| Lymphoids: T cells CD3+ NK1.1- | Live cells/CD45+ Immune Cells/CD11b- CD11c- Lymphoid Cells/CD3+ CD161- T cells |
| Lymphoids: T cells CD3+ CD4+ CD8+ | Live cells/CD45+ Immune Cells/CD11b- CD11c- Lymphoid Cells/CD3+ CD161- T cells/CD4+ CD8+ T cells |
| Lymphoids: T cells CD3+ CD4+ CD8- | Live cells/CD45+ Immune Cells/CD11b- CD11c- Lymphoid Cells/CD3+ CD161- T cells/CD4+ CD8- T cells |
| Lymphoids: T cells CD4+ Effector Memory CD62L- CD44+ | Live cells/CD45+ Immune Cells/CD11b- CD11c- Lymphoid Cells/CD3+ CD161- T cells/CD4+ CD8- T cells/Q1: CD62L- CD44+ Effector Memory CD4+ |
| Lymphoids: T cells CD4+ Central Memory CD62+ CD44+ | Live cells/CD45+ Immune Cells/CD11b- CD11c- Lymphoid Cells/CD3+ CD161- T cells/CD4+ CD8- T cells/Q2: CD62L+ CD44+ Central Memory CD4+ |
| Lymphoids: T cells CD4+ Naive CD62L+ CD44- | Live cells/CD45+ Immune Cells/CD11b- CD11c- Lymphoid Cells/CD3+ CD161- T cells/CD4+ CD8- T cells/Q3: CD62L+ CD44- Naive CD4+ |
| Lymphoids: T cells CD4+ CD62L- CD44- | Live cells/CD45+ Immune Cells/CD11b- CD11c- Lymphoid Cells/CD3+ CD161- T cells/CD4+ CD8- T cells/Q4: CD62L- CD44- CD4+ |
| Lymphoids: T cells CD3+ CD8+ CD4- | Live cells/CD45+ Immune Cells/CD11b- CD11c- Lymphoid Cells/CD3+ CD161- T cells/CD4- CD8+ T cells |
| Lymphoids: T cells CD8+ Effector Memory CD62L- CD44+ | Live cells/CD45+ Immune Cells/CD11b- CD11c- Lymphoid Cells/CD3+ CD161- T cells/CD4- CD8+ T cells/Q1: CD62L- CD44+ Effector Memory CD8+ |
| Lymphoids: T cells CD8+ Central Memory CD62L+ CD44+ | Live cells/CD45+ Immune Cells/CD11b- CD11c- Lymphoid Cells/CD3+ CD161- T cells/CD4- CD8+ T cells/Q2: CD62L+ CD44+ Central Memory CD8+ |
| Lymphoids: T cells CD8+ Central Memory CD62L+ CD44+ Ly6C+ | Live cells/CD45+ Immune Cells/CD11b- CD11c- Lymphoid Cells/CD3+ CD161- T cells/CD4- CD8+ T cells/Q2: CD62L+ CD44+ Central Memory CD8+/Central Memory T cells Ly6C+ |
| Lymphoids: T cells CD8+ Naive CD62L+ CD44- | Live cells/CD45+ Immune Cells/CD11b- CD11c- Lymphoid Cells/CD3+ CD161- T cells/CD4- CD8+ T cells/Q3: CD62L+ CD44- Naive CD8+ |
| Lymphoids: T cells CD8+ CD62L- CD44- | Live cells/CD45+ Immune Cells/CD11b- CD11c- Lymphoid Cells/CD3+ CD161- T cells/CD4- CD8+ T cells/Q4: CD62L- CD44- CD8+ |
| Lymphoids: T cells CD3+ CD4- CD8- | Live cells/CD45+ Immune Cells/CD11b- CD11c- Lymphoid Cells/CD3+ CD161- T cells/CD4- CD8- T cells |
| Lymphoids: CD3- NK1.1- | Live cells/CD45+ Immune Cells/CD11b- CD11c- Lymphoid Cells/CD3- CD161- Non T cell Lymphoids |
| Lymphoids: B cells CD19+ | Live cells/CD45+ Immune Cells/CD11b- CD11c- Lymphoid Cells/CD3- CD161- Non T cell Lymphoids/CD19+ B cells |
| Lymphoids: B cells CD19+ CD62L- CD44+ | Live cells/CD45+ Immune Cells/CD11b- CD11c- Lymphoid Cells/CD3- CD161- Non T cell Lymphoids/CD19+ B cells/Q1: CD62L- CD44+ |
| Lymphoids: B cells CD19+ CD62L+ CD44+ | Live cells/CD45+ Immune Cells/CD11b- CD11c- Lymphoid Cells/CD3- CD161- Non T cell Lymphoids/CD19+ B cells/Q2: CD62L+ CD44+ |
| Lymphoids: B cells CD19+ CD62L+ CD44- | Live cells/CD45+ Immune Cells/CD11b- CD11c- Lymphoid Cells/CD3- CD161- Non T cell Lymphoids/CD19+ B cells/Q3: CD62L+ CD44- |
| Lymphoids: B cells CD19+ CD62L - CD44- | Live cells/CD45+ Immune Cells/CD11b- CD11c- Lymphoid Cells/CD3- CD161- Non T cell Lymphoids/CD19+ B cells/Q4: CD62L- CD44- |
| Lymphoids: CD19- SSClo | Live cells/CD45+ Immune Cells/CD11b- CD11c- Lymphoid Cells/CD3- CD161- Non T cell Lymphoids/CD19- SSC-int |
| Lymphoids: Mast CD19- SSClo FceR1a | Live cells/CD45+ Immune Cells/CD11b- CD11c- Lymphoid Cells/CD3- CD161- Non T cell Lymphoids/CD19- SSC-int/FceR1a+ Mast cells |
| Lymphoids: NK cells NK1.1+ CD3- | Live cells/CD45+ Immune Cells/CD11b- CD11c- Lymphoid Cells/NK cells |
| Lymphoids: NK cells NK1.1+ Ly6C- CD62L+ | Live cells/CD45+ Immune Cells/CD11b- CD11c- Lymphoid Cells/NK cells/Q1: Ly6C- CD62L+ |
| Lymphoids: NK cells NK1.1+ Ly6C+ CD62L+ | Live cells/CD45+ Immune Cells/CD11b- CD11c- Lymphoid Cells/NK cells/Q2: Ly6C+ CD62L+ |
| Lymphoids: NK cells NK1.1+ Ly6C+ CD62L- | Live cells/CD45+ Immune Cells/CD11b- CD11c- Lymphoid Cells/NK cells/Q3: Ly6C+ CD62L- |
| Lymphoids: NK cells NK1.1+ Ly6C- CD62L- | Live cells/CD45+ Immune Cells/CD11b- CD11c- Lymphoid Cells/NK cells/Q4: Ly6C- CD62L- |
| Basophils FceR1a CD45lo | Live cells/CD45lo FceR1a+ Basophils |
| Dead cells | Dead cells (UV Zombie+) |

**Supplemental Table 4: Immune cell frequencies in reproductive and splenic tissues.** FlowJo outputs of raw counts, normalized CD45+ cells/gram of tissue, cell subsets as proportions of CD45+ cells, and cell subsets as proportions of a parent cell type for individual mice described by HMb (H) or GF (G) background, microbial treatment, timepoint, and tissue.
